# Australia’s endangered giant kelp forests face genetic erosion and rising climate exposure

**DOI:** 10.64898/2026.12.23.776223

**Authors:** Hugo J. Scharfenstein, Jakop Schwoerbel, Cintia Iha, Rebecca Jordan, Andrew Carroll, Cayne Layton, Yaming Wang, Anusuya Willis

## Abstract

Giant kelp (*Macrocystis pyrifera*) forests are declining worldwide and nowhere is this collapse more evident than in southeast Australia. Yet, conservation and restoration of this endangered foundation species proceed without the genetic baseline needed to assess genetic risk and adaptive potential. We sequenced 632 giant kelp genomes spanning the Australian range and placed them in a global context with 363 published East Pacific genomes. Gene flow was strongly restricted in Australia, while the most imperilled populations were Tasmanian. Northern and western Tasmanian populations, and Port Arthur in the southeast, were most inbred, whereas eastern Tasmanian populations retained higher genetic diversity. Heat-stress assays identified southeast Tasmanian populations as the most heat-sensitive, with heat tolerance increasing in warmer, nutrient-poorer environments. A genome-wide association study identified two loci strongly associated with heat tolerance and 26 with weaker associations, mostly population-restricted, suggesting a polygenic and partly population-specific basis. Genotype-environment associations linked putatively adaptive variation to temperature, salinity and current gradients, and secondarily to nutrients, projecting the greatest genomic offset for southeast Tasmania. Preserving Australia’s remnant giant kelp forests will require protecting genetically diverse, but heat-sensitive, reservoirs and rescuing genetically impoverished populations. Restoration should draw on source populations that balance genetic health against climate risk.

## Introduction

Few marine organisms shape coastal ecosystems as profoundly as the giant kelp (*Macrocystis pyrifera*). The world’s tallest seaweed, it forms underwater forests up to 30 metres tall that underpin the productivity of temperate coastlines across the Pacific, south Atlantic and sub-Antarctic islands^1^. Giant kelp forests form a canopy that attenuates water flow and light, creating a unique understory habitat for numerous species^2,3^, including commercially valuable lobsters and abalone^4^.

Kelp forest abundance is declining globally by 2% annually^5^, threatening temperate reef productivity. Ocean warming and marine heatwaves underpin these losses^6^, but changes vary regionally, shaped by local stressors including urchin overgrazing and invasive macroalgae^7^. Giant kelp forests are rapidly disappearing at their low-latitude margins, with extensive losses recorded after the 2014–2016 and 2017–2018 marine heatwaves in Baja California^8^, southern British Columbia^9^ and northern New Zealand^10^.

The collapse of giant kelp forests has spurred restoration projects from California to Tasmania^11^. Most aim to increase giant kelp forest cover by transplanting adult sporophytes, seeding reefs with juveniles reared from local broodstock and culling overabundant urchins^11^. These efforts have rarely aimed to build resilience against the primary drivers of loss (warming, marine heatwaves and urchin grazing), even though the persistence of restored and remnant forests depends on their capacity to tolerate and adapt to these stressors.

Genetic diversity underpins the capacity of populations to persist and adapt to environmental change, whereas low genetic diversity and inbreeding reduce fitness and constrain adaptation^12^. Restoration therefore needs to consider the genetic condition of both restored and source populations, which requires a genetic baseline defining genetic diversity and adaptive capacity in populations^13^. Such a baseline can resolve population structure and genetic risk, delineating management units, informing strategies to safeguard remnant populations^14^ and guiding source population selection to avoid maladaptive interventions^15^.

Whole-genome sequencing (WGS) studies have begun establishing the baselines for genomics-informed giant kelp conservation and restoration in the East Pacific. In British Columbia, WGS of giant kelp revealed small populations that are dominated by genetic drift, with low effective population sizes linked to reduced genetic diversity and elevated inbreeding^14^. In Chile and California, WGS identified two giant kelp ecomorphs shaping population structure, relevant to stock selection^16^.

Building resilience to climate change also requires understanding the genetic basis of adaptive traits, particularly heat tolerance^17^. In East Pacific giant kelp, heat tolerance has a genetic basis^18^ and decreases with latitude, with low-latitude Peruvian populations more tolerant than Chilean and North American ones^19^. Identifying genetic variation in heat tolerance would guide the selection of heat-tolerant stock and the deliberate movement of genetic material between populations (i.e., assisted gene flow) to bolster the evolutionary resilience of remnant forests under ocean warming.

Southeast Australia was once home to extensive giant kelp forests, which have now largely disappeared^20–22^ as the strengthening East Australian Current transports warm, nutrient-poor water southwards^23^, and enables the poleward range expansion of the longspined sea urchin^24^. Remnant giant kelp forests persist mainly between Cape Jaffa (South Australia) and Cape Otway (southwest Victoria), in east Victoria, the Bass Strait islands and Tasmania. Despite the significance of giant kelp forests, genomic resources are lacking to resolve range-wide population structure, genetic health or adaptive variation^25,26^.

Here, we present a comprehensive WGS study of Australian giant kelp. We sequenced 632 genomes spanning the Australian range of the species and contextualised them within the distribution of East Pacific genomes. We resolved fine-scale population structure, quantified connectivity and assessed key indicators of genetic health. Finally, we combined heat-stress assays and genome-wide scans to examine the genetic basis of heat tolerance and local adaptation, informing climate-adaptive conservation and restoration of this endangered species.

## Methods

### Sample collection

Blades were collected for WGS from 632 giant kelp sporophytes (409 in 2024 and 223 in 2025) at 40 sites across the Southeast Australian Shelf, spanning seven regions: southeast, northeast, north and west Tasmania, east and west Victoria, and South Australia (Fig. S1, Table S1). Three blades per sporophyte, from a single young frond, were blotted dry and stored in silica gel beads until DNA extraction. For a subset of individuals (n = 451 from 26 sites; Table S1), three meristematic disks were first cut from the base of three blades, 1.5–2 cm from the pneumatocyst, for heat-tolerance assays. Disks were cut prior to drying the sporophytes and held in 0.22 μm filtered seawater during transport to the CSIRO Marine Laboratories (Hobart, Tasmania). All processing for sequencing and heat tolerance assays was completed within 36 hours of collection.

### DNA extractions & sequencing

DNA extractions were carried out using a CTAB-based protocol as described by Scharfenstein et al.^27^ (see Supplementary Methods for a detailed protocol). All DNA samples were submitted to Azenta Life Sciences for whole-genome sequencing (2 x 150 bp, paired-end) on an Illumina NovaSeq 6000 platform. Libraries were prepared at the sequencing facility from 200 ng of DNA per sample using a VAHTS Universal Plus DNA Library Prep Kit for Illumina V2 (Vazyme). Genomic DNA was randomly fragmented to <500 bp, end-repaired, 5’-phosphorylated and dA-tailed, then ligated to adaptors. Fragments ∼410 bp (insert size ∼350 bp) were size selected with VAHTS DNA Clean Beads (Vazyme), amplified by 6–8 cycles of PCR and quantified on a Qubit 3.0 fluorometer (Invitrogen). Libraries were multiplexed with a six-bp index on the P7 primer, targeting 20x coverage per sample. Demultiplexing was performed using *bcl2fastq* v2.20^28^. Read pairs were discarded if either read contained adapter sequences or >10% N bases or if the proportion of per-read low-quality bases (Q<20) exceeded 0.5.

### Additional genomic datasets

In addition to the 632 samples sequenced in this study, two Australian samples were retrieved from Scharfenstein et al.^27^: one from Victoria (NCBI BioProject ID: PRJNA1405138) and one from Tasmania (PRJNA1357414). The 634 Australian samples are hereafter referred to as the ‘Australian cohort’. To place the Australian samples in a global context, publicly available WGS data were additionally retrieved from three studies, contributing 363 samples from 52 sites across the North and South American range of giant kelp: British Columbia and Washington (PRJNA1164249)^14^, California (PRJNA661280)^29^, California and Chile (PRJNA938791)^16^. Together with the Australian samples, these East Pacific samples formed the ‘Global cohort’ (Table S2). See Table S3 for the complete list of WGS samples used in this study.

### Read alignment & variant calling

Processed reads were aligned to the Victorian giant kelp reference genome^27^ using *BWA-MEM2* v2.2.1^30^. Alignments were sorted by coordinate and indexed using *SAMtools* v1.19.2^31^, while duplicates were marked using *Picard MarkDuplicates* v3.0.0^32^. Alignment statistics were computed using *SAMtools flagstat* and *coverage* (see Fig. S2 and Table S3 for a summary of alignment statistics). Samples with a mean genome-wide coverage of properly paired reads below 10× were discarded, removing two Australian samples (632 samples retained) and seven further samples from the Global cohort (988 samples retained; Table S4). Retained Australian samples yielded a mean of 86.9 million paired-end reads/sample (13 Gbp), of which 92.3% (57–96.1%) aligned as properly paired to the Victorian reference genome, resulting in a mean coverage of 22.5× (11.9–68.5×). Mean coverage was 21.7× (11.4–50.5×) for the 238 samples from British Columbia and Washington, 15.8× (10.2–24.4×) for the 58 Californian samples and 16.5× (13.0–21.6×) for the 60 Chilean samples.

Per-sample variant calling was performed with *DeepVariant*^33^, using a *M. pyrifera*-specific retrained model^34^. Briefly, the model was fine-tuned from the human whole-genome *DeepVariant* model, using Illumina reads of one individual labelled with variants called from PacBio HiFi reads of the same individual, mixed equally with human training examples. Compared with the default human model, the *M. pyrifera* retrained model reduced variant-calling errors by 36% and Hardy-Weinberg violations in cohort calls by 83%^34^. Individual gVCF files from the *M. pyrifera*-trained *DeepVariant* model were jointly genotyped using *GLnexus* v1.4.1^35^. Two cohort-level VCF files were produced: one for the Australian cohort and another for the Global cohort.

### SNP filtering

Variants were filtered from each cohort using *BCFtools* v1.20.0^31^ in four sequential steps. First, only variants on the 34 largest autosomal scaffolds (≥ 2 Mbp) were retained, after excluding the two scaffolds containing the male (scaffold_06) and female (contig_31) sex-determining regions^27^. Second, per-sample genotype calls were set to missing when per-sample read depth was below 5 (FMT/DP < 5) using *BCFtools +setGT*. Third, sites were filtered to biallelic SNPs only (-m2 -M2 -v snps) with a minimum site quality of 30 (QUAL ≥ 30), minimum mean genotype quality of 20 (MEAN(FMT/GQ) ≥ 20), mean depth between 10 and 50 (MEAN(FMT/DP) ≥ 10 and ≤50), maximum missing genotype proportion of 20% (F_MISSING ≤ 0.2), and a proportion of heterozygous genotypes among non-missing calls under 75%. See Fig. S3–S4 for site- and individual-level quality statistics of the Australian and Global cohort. Fourth, individuals with more than 30% missing genotypes were removed. This resulted in two samples being removed for the Australian cohort (remaining samples = 630) and a further four samples from the Global cohort (remaining samples = 982; Table S4). Quality filtering retained 7,635,018 SNPs for the Australian cohort and 20,703,216 SNPs for the Global cohort.

The quality-filtered VCF file was further filtered to remove rare variants based on minor allele frequency (MAF) or minor allele count (MAC). This produced three SNP datasets per cohort for analysis: (1) all SNPs that passed quality filtering, (2) filtered by MAF ≥ 0.05 (hereafter ‘MAF-filtered’ dataset), and (3) filtered MAC ≥ 3 (hereafter ‘MAC-filtered’ dataset). MAC filtering retained 5,939,183 Australian and 16,726,580 Global SNPs, while MAF filtering retained 1,065,385 and 4,924,915 SNPs, respectively. Transition/transversion (T_s_/T_v_) ratios were calculated from biallelic SNPs with *VCFtools* v0.1.16^36^ (using --TsTv-summary), before (T_s_/T_v_ = 1.34 and 1.63 for the Australian and Global cohorts) and after rare variant filtering (T_s_/T_v_ = 1.30–1.33 and 1.64–1.69, respectively). The SNP filtering criteria used in subsequent analyses are summarised in Table S5.

Pairwise relatedness was inferred for each cohort using the KING-robust kinship coefficient, estimated with *PLINK* v2.0α6.12^37^ (--make-king-table option). For the Australian cohort, kinship was estimated across all samples from the MAF-filtered dataset (Fig. S5A). For the Global cohort, kinship was estimated within each region (Australia, British Columbia–Washington, California and Chile), with MAF ≥ 0.05 applied within each region (Fig. S5B). Individuals with a KING coefficient > 0.354, indicative of monozygotic twins or duplicate samples^38^, were removed from all subsequent genomic analyses. Related individuals were pruned to retain the maximum number of samples, iteratively excluding the sample with the most related pairs until no pairs exceeded the kinship threshold. Nine monozygotic twins/duplicate samples were removed from the Australian cohort (remaining samples = 621), while an additional 29 samples spanning Canada, USA and Chile were removed from the Global cohort (remaining samples = 944; Table S4). A second, more stringent version of each dataset additionally excluded first-degree relatives (KING > 0.177), removing one sample from the Australian cohort and a further 14 from the Global cohort (Table S4). This resulted in 620 samples for the Australian cohort and 929 for the Global cohort.

### Population structure

Population structure was estimated separately for the Australian and Global cohorts, after removing first-degree relatives and pruning for linkage disequilibrium (LD; Table S5). Population structure analyses of the Australian cohort were based on the MAF-filtered dataset, whereas analyses of the Global cohort were based on the MAC-filtered dataset, which seemingly retained region-specific variants otherwise removed by MAF-filtering, better resolving structure among East Pacific samples (Fig. S6). SNPs were pruned for LD with *PLINK* v2.0α6.12 using a sliding window of 50 SNPs, a step size of 5 SNPs and a r² threshold of 0.1. To select the r² threshold, LD decay was visually inspected using *PopLDdecay* v3.43^39^ on subsets of each cohort (Fig. S7). For the Australian cohort, subsets corresponded to the seven geographical regions defined in ‘Sample collection’ (27–252 samples and 295,614–745,363 SNPs per subset; Table S5). For the Global cohort, subsets comprised these regions plus the populations identified by Bemmels et al.^14^ for the East Pacific (25–252 samples and 734,390–5,823,819 SNPs per subset).

Principal component analysis of the LD-pruned datasets (Australian cohort = 620 samples and 74,146 SNPs with MAF ≥ 0.05; Global cohort = 929 samples and 5,464,341 SNPs with MAC ≥ 3) was performed with *PLINK* v2.0α6.12 (--pca option). Ancestry proportions were estimated with *fastSTRUCTURE* v1.0^40^ with simple priors for K = 2–15. Ten independent replicates were run per K value, with five-fold cross-validation. The replicate with the highest marginal likelihood for each K was retained. The optimal K was selected using *StructureSelector*^41^ to apply the Puechmaille method^42^ and further corroborated using *chooseK.py* from *fastSTRUCTURE* to determine the K value that best explained structure in the dataset (Fig. S8). For the Global cohort, the LD-pruned dataset (5,464,341 SNPs) was randomly thinned to 100,000 SNPs to keep *fastSTRUCTURE* computationally tractable.

### Population connectivity

Effective migration surfaces were estimated across the Australian range using *FEEMS v2.0.1*^43^. To produce a marine-only deme grid, a triangular discrete global grid (ISEA projection, aperture 4) was generated over the southeastern Australian shelf (139–151°E, 36– 44.5°S) at ∼14 km resolution using *dggridR* v3.1.1^44^. Cells were retained only where their centroid intersected marine waters, defined by the IHO Sea Areas polygon (World Seas IHO v3). The MAF-filtered dataset with first-degree relatives removed was further filtered to SNPs with ≤ 5% missing genotypes, limiting the mean imputation of missing genotypes by *FEEMS*, and pruned for linkage disequilibrium (r² < 0.1; Table S5). Individuals were assigned to their nearest deme, yielding a graph with 32 nodes and 1,060 edges. As per Marcus et al.^43^, the smoothness (λ) and node-specific variance (λ_q_) penalties were evaluated by leave-one-out cross-validation over a grid of log-spaced λ values (10⁻^3^–10²) and λ_q_ values (10⁻²–10²; Fig. S9). Cross-validation selected λ = 100, whereas cross-validation error was near-flat across λ_q_, so λ_q_ was set to 0.01 after visually comparing surfaces fitted across both penalties, as recommended by the *FEEMS* authors. Model fit was assessed by regressing empirical against fitted genetic distances among observed demes (R² = 0.814).

Recent migration rates between Australian populations were estimated using *BA3-SNPs* v1.1^45^, a re-implementation of *BayesAss* v3.0.4^46^ for genome-scale SNP datasets. To test whether estimates were robust to the choice of SNPs, the LD-pruned MAF-filtered dataset (SNPs with ≤ 5% missing genotypes retained; Table S5) was split into five non-overlapping random subsets of 10,000 SNPs. Mixing parameters (ΔM, ΔA, ΔF) were tuned for each subset with *BA3-SNPs*-*autotune*, targeting acceptance rates of 0.35–0.45. The selected values across all subsets were ΔM = 0.05, ΔA = 0.2125 and ΔF = 0.0125–0.0188. Five independent chains with different random seeds were run per subset for 20,000,000 iterations, discarding the first 2,000,000 as burn-in and sampling every 1,000 iterations. Convergence was assessed by confirming that acceptance rates were within the recommended range of 0.2–0.6, and by inspecting trace files with *Tracer* v1.7. Posterior migration rate means and standard deviations were pooled across chains within each subset and averaged across subsets. Migration rates are reported for each population pair as mᵢⱼ, the proportion of individuals in population *i* that are migrants from population *j* per generation.

Between-population divergence was estimated as Weir and Cockerham’s fixation index (F_ST_) and absolute nucleotide divergence (d_XY_) for each pair of Australian populations using *pixy* v2.2.0^47^, which requires both variant and invariant sites. To this end, an all-sites MAC-filtered dataset was generated (Supplementary Methods). Both F_ST_ and d_XY_ were calculated in non-overlapping 10 Kbp windows and aggregated to genome-wide estimates as ratios of summed components across windows, as recommended by *pixy*.

The distribution of genetic variation across spatial scales was assessed by hierarchical analysis of molecular variance (AMOVA)^48^. Genetic variation was partitioned among Australian populations, sites within populations and individuals within sites, using a LD-pruned (r² < 0.1) MAC-filtered dataset (620 individuals, 2,504,229 SNPs; Table S5). Euclidean distances between individual genotypes, with missing genotypes set to the SNP mean, were analysed with *pegas* v1.4^49^. Significance was assessed with 999 permutations.

### Genetic variation

Within-population nucleotide diversity (π) was estimated from the Australian and Global cohorts using *pixy* v2.2.0, using the all-sites MAC-filtered dataset that includes both variant and invariant sites. For each cohort, π was estimated for each population in non-overlapping 10 Kbp windows and per-window statistics were aggregated to scaffold- and genome-level estimates as ratios of summed components, as recommended by *pixy*.

For each cohort, Tajima’s D was estimated for each population from the MAC-filtered dataset with *VCFtools* v0.1.16 in non-overlapping 10 Kbp windows. Per-window estimates of Tajima’s D were averaged per scaffold and across the genome, with each estimate weighted by the number of SNPs in the window.

### Inbreeding and effective population size

Prior to inferring inbreeding and the effective population sizes of giant kelp populations, two key parameters were estimated: the per-generation mutation rate (μ) was estimated from sequence divergence with *Nereocystis luetkeana* and the recombination rate (r) with *ReLERNN* v2.0.0^50^ (Supplementary Methods).

#### Inbreeding

Inbreeding was measured as the proportion of each genome in runs of homozygosity (ROH) longer than 100 Kbp (F_ROH > 100 Kbp_). For both the Australian and Global cohorts, the MAC-filtered dataset was split by population using *VCFtools* v0.1.16. ROH were identified in each individual with *BCFtools RoH* v1.20.0^51^, run separately for each population, with per-site allele frequencies estimated from the genotype likelihoods of all individuals in that population (--estimate-AF PL,-) and population-specific recombination rates (Table S6). F_ROH > 100 Kbp_ was calculated for each individual as the summed length of ROH >100 Kbp divided by the total length of the 34 scaffolds analysed (497 Mbp).

#### Effective population size

Contemporary effective population size (N_e_) was estimated for each Australian population from the MAC-filtered dataset using *currentNe2* v1.0.1^52^. At sites sampled on more than one occasion (n = 4/40), only individuals from a single sampling event were retained to avoid potentially combining individuals from different generations (Table S7). Sampling sites that prevented *currentNe2* from producing estimates or yielded unreliable estimates (n = 4/40), possibly due to population substructure and/or excess homozygotes, were also excluded (Table S7). To reduce bias in N_e_ estimations caused by excess missing data and different sample sizes^53^, individuals with more than 20% missing genotypes were excluded, and populations comprising more than one sampling site and more than 30 individuals were downsampled to 30, drawn evenly across sampling sites while prioritising individuals with the least missing data. SNPs with more than 10% missing genotypes were removed, leaving 153,133–460,904 SNPs per population (Table S5). For each population, a panmictic model and a metapopulation model accounting for subpopulation structure (-x) were tested, using population-specific *ReLERNN* recombination rate estimates (-r; Table S6). As per Santiago et al.^52^, the panmictic model estimate was retained when its 90% confidence interval (CI) overlapped that of the metapopulation model (-x) estimate, or when the metapopulation model produced no estimate.

Historical N_e_ trajectories of each Australian population were reconstructed using *GONE2* v2.0.0^52^, from the same MAC-filtered dataset prepared for *currentNe2* (Table S5, S7). Scaffolds shorter than 20 cM, the minimum length required by *GONE2*, were excluded (n = 22/34 scaffolds remaining, 368.5 Mbp), with scaffold lengths in cM derived from the cohort-wide *ReLERNN* recombination rate (1.53 cM/Mbp; Supplementary Methods). For each population, 10 iterations were run on non-overlapping random subsets of 100,000 SNPs (drawn from 3,289,723–4,304,182 SNPs per population), fitting both panmictic and metapopulation models. The model was selected as for *currentNe2*, except for the Port Arthur population, where the panmictic model was retained as the metapopulation model returned an implausible trajectory (N_e_ = 2–8 for ∼135 generations). N_e_ trajectories were summarised as the harmonic mean across iterations at each generation, with uncertainty corresponding to the range of N_e_ across iterations. Generations were converted to calendar years assuming a generation time of one year, with 2024 as the sampling year (generation 0), so that the most recent estimate corresponds to 2023. Trajectories of populations sampled in 2025 are therefore offset by one year.

### Heat tolerance assays

#### Experimental design

Heat tolerance was assayed for 451 Australian giant kelp sporophytes from 26 sampling sites using meristematic disks (see ‘Sample collection’). For each sporophyte, a disk was distributed into each of three temperature treatments: 15, 20 and 23°C. These temperatures were selected as they span the thermal range of *M. pyrifera*, 15°C being close to the thermal optimum while 20°C and 23°C approach the upper thermal limit^54^. Disks were maintained individually in 4 ml of 0.22 µm filtered-seawater in 8-well rectangular dishes (Nunc, cat. no. 267062). Disks were acclimated for up to six days at the ambient seawater temperature at collection (10–14 °C), after which temperature was ramped at 2°C per day until the target temperature was reached. Disks were maintained for 21–29 days at 15°C, 19–27 days at 20°C and 6 days at 23°C, or until the disk was dead (i.e., no longer pigmented, fully degraded or no longer photosynthetically active). Filtered seawater was fully refreshed weekly. The disks were maintained throughout the assay under a 12:12 h light:dark cycle at 75–85 µmol photons m⁻² s⁻¹.

#### Measurements

Once the target temperature was reached, the maximum quantum yield of photosystem II (F_v_/F_m_) of each disk was measured three times per week (every 2–3 days) with an imaging pulse-amplitude-modulated fluorometer (Maxi IMAGING-PAM M-Series; Walz, Effeltrich, Germany). Measurements were performed four hours after the end of the dark period. Disks were dark-adapted at their temperature treatment for 15 min prior to measurement. Instrument settings were: light intensity = 1, gain = 1, damping = 2, saturating pulse width = 0.8 s, saturating pulse intensity = 6. To calculate the F_v_/F_m_ of a disk, fluorescence images were exported from the imaging-PAM as TIFF files and analysed in *ImageJ* v1.54g^55^, using a custom macro (see ‘Data Availability’ section). The area of each disk was delineated automatically by auto-thresholding followed by particle detection (≥ 1,000 pixels, particles touching the image edge excluded, interior holes included). Every automatically defined region was visually inspected and, where thresholding failed to accurately capture the disk area, replaced by a manually drawn region. Within the retained area, F_v_/F_m_ was calculated per pixel as (F_m_ − F_o_)/F_m_, excluding pixels with F_m_ = 0, and the disk F_v_/F_m_ was the mean across contributing pixels (negative values set to 0). The number of pixels in the region (disk area) and the number of pixels with F_v_/F_m_ < 0.1 (considered necrotic pixels) were recorded for each disk and measurement. Disk surface area (cm²) was measured on day 1–3 from colour images taken after the imaging-PAM measurements alongside a millimetre ruler, by automated colour thresholding in *ImageJ* v1.54g, with all automated outlines visually inspected.

#### Data analysis

Prior to analysis, F_v_/F_m_ measurements were quality controlled. Measurements affected by accidental water loss from wells (nine disks, three to seven timepoints each) were removed. Disks that were visibly damaged (torn, folded or necrotic) on day one (33 disks), identified from colour images, and disks overgrown by a contaminant (two disks) were removed. Disks with an abnormally low mean F_v_/F_m_ on day one, considered as compromised/damaged prior to heat exposure, were removed based on the absolute deviation from the median^56^, applied separately for each temperature. Disks were excluded if their F_v_/F_m_ was below the median minus 2.5 times the median absolute deviation, scaled by 1.4826^57^. The resulting thresholds at 15, 20 and 23°C were 0.505, 0.469 and 0.262, removing 54, 74 and 87 disks, respectively. After quality control, 405 sporophytes (1,092 disks: 385, 365 and 342 at 15, 20 and 23°C, respectively) from 26 sites, spanning nine populations (n_sporophytes_ = 15–68 per population), were retained for analysis.

Three heat-tolerance metrics were derived from the quality-controlled F_v_/F_m_ data. The first metric was daily rate of F_v_/F_m_ decline, corresponding to the negative slope of a linear model fit to each disk’s F_v_/F_m_ over days 1–17 at 15 and 20°C and days 1–4 at 23°C. The second metric was mortality, corresponding to the proportion of disks dead (mean F_v_/F_m_ < 0.01) by day 17 at 15 and 20°C and day 6 at 23°C, with disks no longer imaged after death considered dead thereafter. The third metric was tissue necrosis, corresponding to the percentage of disk pixels with F_v_/F_m_ < 0.1 on day 17 at 15 and 20°C and day 4 at 23°C, or the nearest measurement within one day. Dead disks were assigned 100% necrosis, as their per-pixel F_v_/F_m_ reflected background noise (∼16.5% of measurements). The durations used for each metric were chosen to maximise heat effect, while keeping mortality at 15°C low and avoiding durations when most heat-treated disks were fully healthy or dead (Fig. S10).

#### Statistics

Each metric of heat tolerance was averaged per population, with sampling sites weighted equally, and population means under heat were compared with those at 15°C using paired Wilcoxon signed-rank tests (n = 9 populations), with the matched-pairs rank-biserial correlation as effect size (R package *effectsize* v1.0.3^58^). Analyses were conducted in R v4.5.3^59^. Differences between populations were tested separately at 20 and 23°C. Assay (sampling site × year) served as unit of replication, and every statistical model included assay year, acclimation duration and disk surface area as covariates. F_v_/F_m_ decline rates and tissue necrosis were compared on assay means, using linear models weighted by the number of disks per assay and tested by type II F tests. Mortality was modelled with binomial generalised linear mixed models with a random intercept for assay (sampling site × year; package *lme4* v2.0.1^60^) and tested with likelihood-ratio tests. Time to lethality was summarised with Kaplan-Meier curves (package *survival* v3.8.9^61^). Model assumptions were checked with simulated residuals (package *DHARMa* v0.5.0^62^) for all models, including Levene’s test for homogeneity of variance across populations.

Population means of each heat-tolerance phenotype (F_v_/F_m_ decline rate, mortality and tissue necrosis at 20°C and 23°C) were correlated in *R* (Pearson’s r, n = 9 populations) with five environmental variables of the sampling sites, averaged across the sites of each population: maximum monthly mean sea surface temperature, the maximum and cumulative intensity of marine heatwaves, surface nitrate and phosphate concentration. See Supplementary Methods for detail on how environmental variables were obtained. For each phenotype, p-values were corrected (Benjamini–Hochberg) across the five environmental variables.

### Genome-wide scans for heat tolerance and environmental adaptation

#### Genome-wide association study (GWAS)

The genetic basis of heat tolerance was examined through a GWAS of tissue necrosis at 23°C (day 4) and 20°C (day 17) in individuals from the Australian cohort, using the MAF-filtered dataset. After removing individuals with outlying heterozygosity, SNPs with more than 10% missing genotypes or MAF < 0.05 were removed among the remaining genotyped individuals, to account for the reduced number of individuals with phenotypic data (Supplementary Methods). Filtering retained 374 samples and 875,501 SNPs, of which 332 and 353 samples had necrosis measurements at 23°C and 20°C, respectively. Phenotypes were rank-based, inverse-normal transformed. Associations were tested at the individual level with univariate linear mixed models in *GEMMA* v0.98.5^63^. A centred genomic relatedness matrix as a random effect, and assay year, acclimation duration (days) and the first five principal components, to account for population structure, were included as fixed covariates. Principal components were re-calculated from all 374 phenotyped individuals in *PLINK* v2.0α6.12 from SNPs pruned for LD as in the population structure analyses (50-SNP windows, 5-SNP step, r² < 0.1). SNP heritability (h²) was estimated as the proportion of phenotypic variance explained by genomic relatedness in the *GEMMA* null model. SNPs with q < 0.05 (Benjamini-Hochberg false discovery rate) were considered significant, and those with p < 10⁻⁵ suggestive. Suggestive SNPs were grouped into loci by LD clumping with *PLINK* v2.0α6.12 (r² > 0.2 within 250 Kbp of the lead SNP) and loci were annotated with gene models from the Victorian reference genome^27^ (Supplementary Methods; Table S8).

#### Genotype-environment association (GEA) analysis

To identify signatures of local adaptation and associated candidate adaptive SNPs, we used the MAF-filtered dataset to relate site allele frequencies of 1,059,629 SNPs across 40 Australian sampling sites to present-day (2010–2020) environmental conditions using redundancy analysis (RDA) in *vegan* v2.7.5^64^, following Capblancq & Forester^65^. SNPs with more than 10% missing genotypes were removed prior to analysis (Table S5). Allele frequencies were calculated for each sampling site with *PLINK* v2.0α6.12. Since RDA cannot accommodate missing data, SNPs with missing frequencies at two or more sites were removed and the remaining missing frequencies were imputed with the per-SNP median. SNPs with a mean site frequency below 0.05 or above 0.95 were then excluded, resulting in 917,586 SNPs across 40 sampling sites.

Environmental predictors included sea surface temperature, nutrients, salinity, current velocity and light from *Bio-ORACLE* v3^66^, together with marine heatwave exposure derived from GLORYS and analysed with *heatwaveR* v0.5.5^67^ (Supplementary Methods). Population structure was represented by the first three principal components of the LD-pruned SNP dataset (see ‘Population structure’), averaged per sampling site. Latitude and longitude were included to account for geography. Seven environmental predictors were retained by forward selection (Table S9). Genetic variance was partitioned into environmental, population-structure and geographic components using partial RDA and tested by permutation (999 permutations). Candidate SNPs were detected from a partial RDA conditioned on population structure, using Mahalanobis distances of SNP loadings on the first three constrained axes, with a Bonferroni-corrected threshold of α = 0.01 for the number of SNPs tested (as per Capblancq et al.^68^). Outlier SNPs were grouped into independent loci by LD clumping (r² > 0.2 within 250 Kbp of a more significant outlier; Supplementary Methods), and the lead SNP of each locus was retained as a candidate.

Adaptive genetic variation was summarised with an adaptively enriched RDA of the candidate SNPs constrained by the retained environmental predictors^65^. Genomic offset was calculated to estimate the risk of maladaptation of giant kelp populations under future climates. Genomic offset was assessed under three emissions scenarios (SSP1-1.9, SSP2-4.5 and SSP5-8.5) for the three decades 2020, 2030 and 2040, relative to the present-day (2010–2020) baseline. Genomic offset was calculated as the eigenvalue-weighted Euclidean distance between present and predicted future positions on the first two axes of the adaptively enriched RDA^65^. Full details are provided in the Supplementary Methods.

## Results

### Population structure & connectivity

At the global scale, *M. pyrifera* formed six populations: one along the North American coast (British Columbia, Washington and California), one in Chile and four in southeastern Australia (Fig. 1A, S6, S11). Within Australia, the 40 sampling sites resolved into 12 populations: ten in Tasmania and two along mainland Australia (Fig. 1B, S12).

**Figure 1.**
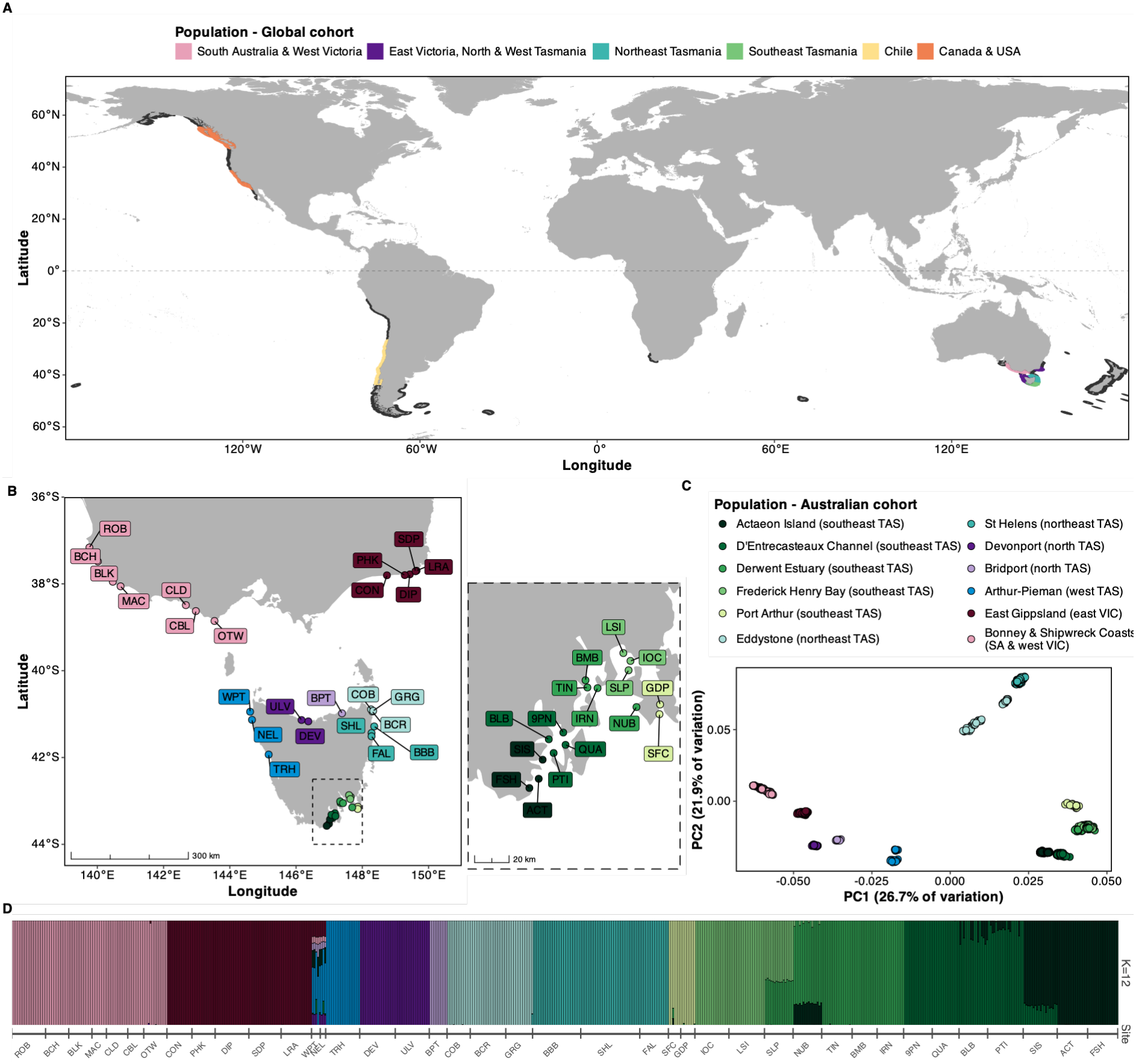
Global distribution and population structure of giant kelp. (**A**) Reported global distribution of giant kelp (dark grey; marine occurrence records from Assis et al.^69^) and whole-genome sequencing sampling sites, coloured by population determined from the Global cohort. For visibility, occurrence records and sampling sites are drawn as coastal buffers of 70 km and 100 km, respectively. (**B**) Distribution of the 40 sampling sites in southeastern Australia, coloured by population. (**C**) Principal component analysis of the Australian cohort (PC1 vs PC2), with samples coloured by population. (**D**) *fastSTRUCTURE* ancestry proportions of Australian individuals at K = 12, the optimal K value, with samples ordered by sampling site. SA = South Australia, TAS = Tasmania, VIC = Victoria.

Connectivity among Australian populations was strongly structured by region (Fig. 2). Effective migration was reduced across the Bass Strait (Fig. 2A), reflected by high differentiation between Tasmanian and mainland populations (F_ST_ = 0.21–0.32, d_XY_ = 1.8–2.3 × 10⁻³; Fig. 2B), and between East Gippsland and the Bonney & Shipwreck Coasts (F_ST_ = 0.22). Within Tasmania, differentiation was low among southeastern populations (F_ST_ = 0.04–0.13) and between the two northeastern populations (F_ST_ = 0.13), but higher between regions (F_ST_ = 0.16–0.38, d_XY_ = 1.8–2.4 × 10⁻³). An AMOVA attributed 38.6% of genetic variation to differences among populations, 10.2% to sampling sites within populations and 51.1% to individuals within sites (Φ_CT_ = 0.39, Φ_SC_ = 0.17, Φ_ST_ = 0.49; p < 0.001).

**Figure 2.**
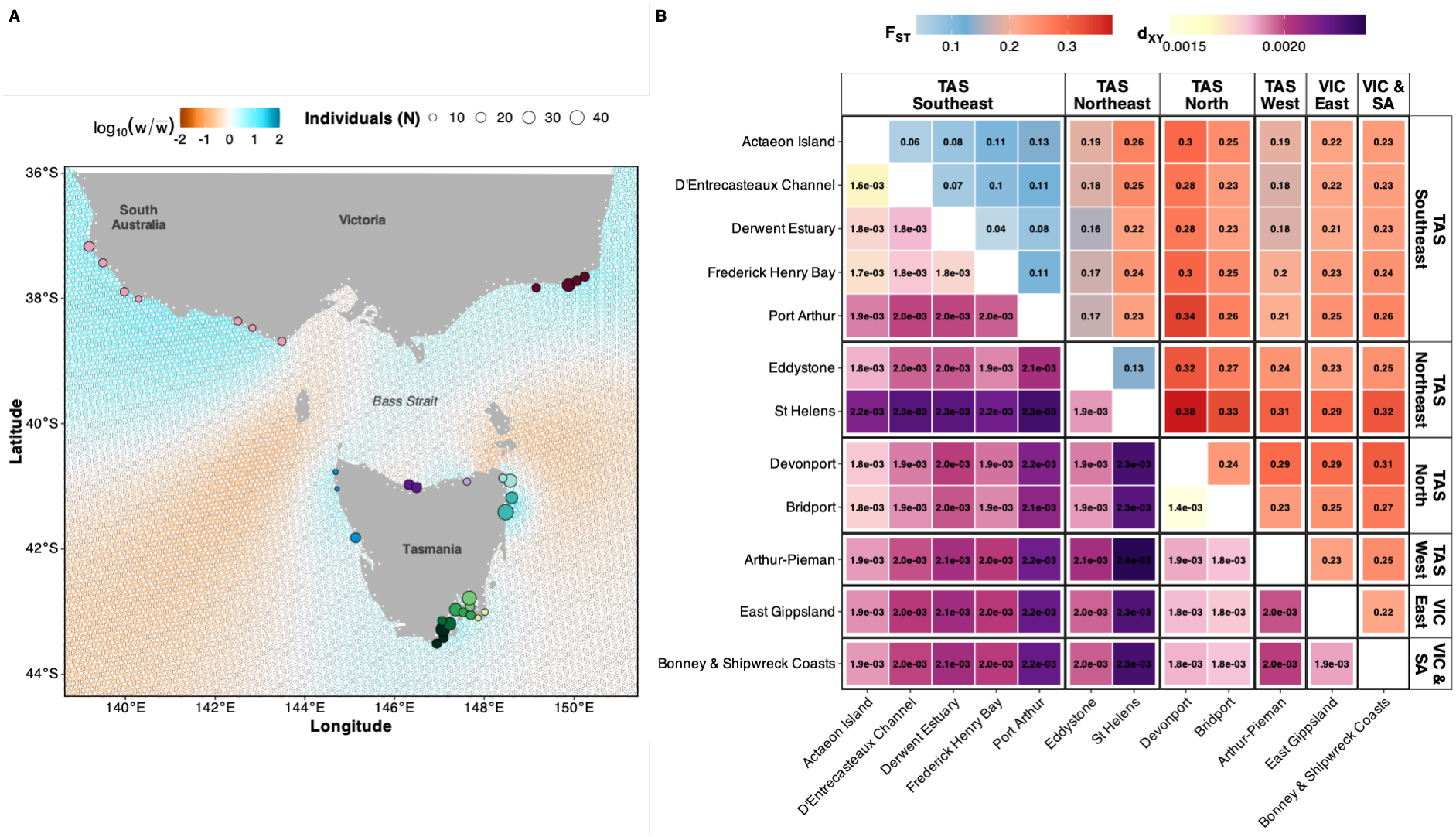
Connectivity and genetic differentiation between Australian giant kelp populations. (**A**) Effective migration surface estimated with *FEEMS*, shown as log₁₀ relative migration rate (w/w̄). Blue hues indicate higher and orange lower effective migration than average. Points mark demes with samples, sized by the number of individuals assigned (N). **(B)** Genome-wide pairwise differentiation estimated with *pixy*, with Weir and Cockerham’s pairwise fixation index (F_ST_) above the diagonal and absolute divergence (d_XY_) below. Populations are ordered geographically and grouped by region. SA = South Australia, TAS = Tasmania, VIC = Victoria.

Migration rates were low among all Australian populations (m ≤ 0.015), with all 95% CIs overlapping zero (Fig. S13, Table S10). Self-recruitment was high throughout (m = 0.83– 0.96).

### Genetic variation & inbreeding

Within Australia, genome-wide nucleotide diversity was highest across west and east Tasmanian populations (π = 0.0014–0.0019), intermediate on the mainland (0.0014–0.0015) and lowest in north Tasmania (0.0010–0.0011; Fig. 3A, Table S11). Median inbreeding was highest in Arthur-Pieman (F_ROH > 100 Kbp_ = 0.33), Port Arthur (0.26) and Devonport (0.25), while lowest in remaining east Tasmanian populations (0.08–0.13; Fig. 3C, Table S12). Short ROH (0.1–0.5 Mbp) dominated in Arthur-Pieman, Bridport and Devonport, whereas Port Arthur had the most long ROH (1–8 Mbp; Fig. S14). These four populations also displayed the highest positive genome-wide Tajima’s D (0.39–0.60; Fig. 3B, Table S11).

**Figure 3.**
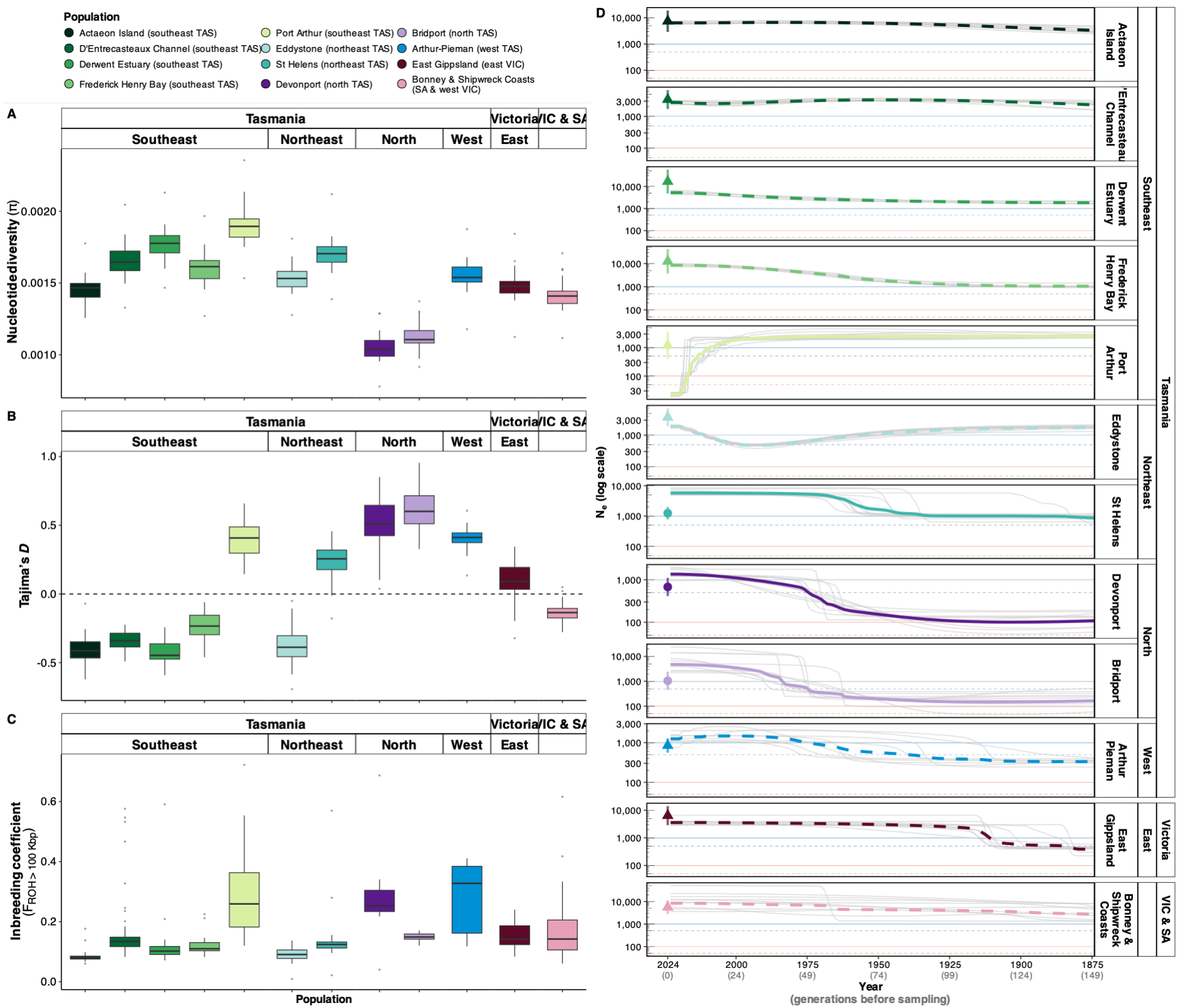
Genetic diversity, inbreeding and effective population size of Australian giant kelp populations. (**A**) Nucleotide diversity (π) and (**B**) Tajima’s D per population, estimated in 10 Kbp non-overlapping windows and summarised per scaffold. Boxplots represent the distribution of scaffold-level estimates within each population (see Table S13 for estimates). (**C**) Inbreeding coefficient (F_ROH > 100 Kbp_) per population, estimated from runs of homozygosity > 100 Kbp. Boxplots represent the distribution of individual-level estimates of F_ROH_ within each population (Table S14). (**D**) Historical and contemporary effective population size (N_e_). Coloured lines show *GONE2* trajectories (harmonic mean of 10 iterations; grey lines, individual iterations) and points show *currentNe2* estimates with 90% confidence intervals at the sampling year. Line type and point shape indicate the demographic model selected for each population (solid line and circle = panmictic; dashed line and triangle = metapopulation). Horizontal lines mark the N_e_ = 50 and 500 thresholds for avoiding inbreeding depression and retaining adaptive potential (dashed lines), and their revised values^70^ of 100 and 1,000 (solid lines). SA = South Australia, TAS = Tasmania, VIC = Victoria.

In the Global cohort, genome-wide nucleotide diversity was approximately four-fold lower in Australia (π = 0.0025–0.0030) and two-fold lower in Chile (0.0060) than in North America (0.0109; Fig. S15, Table S11). Australian populations displayed the lowest Tajima’s D (−0.92 to −0.29 vs 0.70–0.83 elsewhere) and the lowest median inbreeding (F_ROH > 100 Kbp_ = 0.14–0.29 vs 0.43–0.57; Table S12).

### Effective population size (N_e_)

Contemporary N_e_ was highest in the mainland, Eddystone and southeast Tasmanian populations (3,366–16,581, Port Arthur excepted) and exceeded the revised threshold for long-term adaptive potential (N_e_ = 1,000)^70^ in 10/12 populations (Fig. 3D, Table S15). Arthur-Pieman and Devonport were the only populations below the threshold (N_e_ = 678–847), while estimates for Bridport, St Helens and Port Arthur were marginally above (N_e_ = 1,047–1,239, 90% CI 400–3,608). The panmictic model was retained in only three populations (Fig. S16). Across populations, N_e_ (log_10_-transformed) decreased with greater inbreeding (r = −0.73, p = 0.007) but was not correlated with nucleotide diversity (r = 0.33, p = 0.30; Fig. S17).

Historical N_e_ trajectories revealed five demographic patterns (Fig. 3D, S18, Table S16). N_e_ remained stable over the last 150 generations in the D’Entrecasteaux Channel and Actaeon Island populations (1.2–1.9-fold change, 1875–2023). N_e_ increased 2.9–9.2-fold in the Derwent Estuary, Frederick Henry Bay, St Helens and mainland populations. In Bridport, Devonport and Arthur-Pieman, N_e_ remained below 1,000 until ∼1950 (N_e_ = 101–560), before increasing to 1,255–4,729 by 2019–2023. Eddystone underwent an apparent bottleneck (N_e_ = 1,760 in 1875, 473 in 1993, 1,913 in 2023). Only Port Arthur declined, gradually from 1875 (N_e_ = 2,533) to 2000 (1,852) and sharply thereafter (N_e_ = 23 by 2020), well below its *currentNe2* estimate (1,202).

### Heat tolerance assays

Exposure to heat reduced photochemical efficiency (F_v_/F_m_), increased tissue necrosis and mortality of meristematic disks relative to ambient temperature (15°C), most strongly at 23°C (Fig. 4A–C). All three measures of heat tolerance worsened relative to 15°C in all nine populations at 23°C, whereas tissue necrosis and mortality worsened in only seven populations at 20°C (p_Wilcoxon_ ≤ 0.039; Table S17). At 23°C, F_v_/F_m_ declined six times faster than at 15°C, with 68% vs 1% tissue necrosis by day 4 and 91% vs 0% mortality by day 6. Effects at 20°C were milder (28% vs 15% necrosis and 23% vs 12% mortality by day 17).

**Figure 4.**
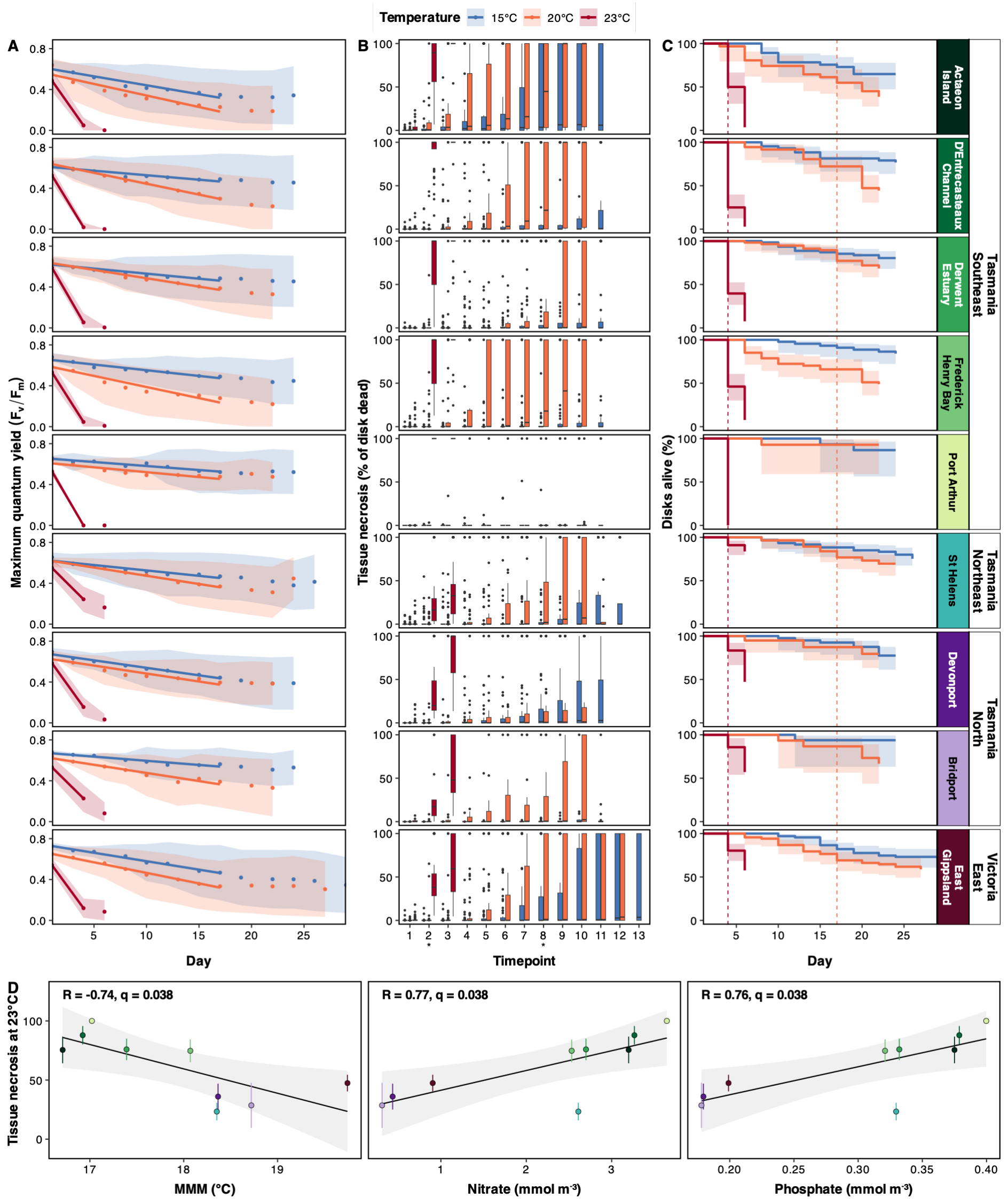
Heat tolerance of meristematic disks from Australian giant kelp sporophytes and its relationship to environmental conditions at the sampling sites. In **A–C**, rows show populations grouped by region. **(A)** Maximum quantum yield of photosystem II (F_v_/F_m_) over time at 15, 20 and 23°C. Points and ribbons show the mean ± 1 standard deviation per timepoint. Lines are least-squares fits to all disks of a population and temperature over days 1–17 (15 and 20°C) and days 1–4 (23°C). **(B)** Tissue necrosis (% of disk area with F_v_/F_m_ < 0.1) at each measurement timepoint, with dead disks set to 100%. Asterisks mark the timepoints used in the GWAS, day 4 at 23°C and day 17 at 20°C. **(C)** Kaplan–Meier estimates of the percentage of disks alive (mean F_v_/F_m_ ≥ 0.01), with 95% confidence bands (log–log). At 23°C, disks were censored at day 6. Dashed lines mark the end of the F_v_/F_m_ decline-rate windows (day 4 at 23°C and day 17 at 15 and 20°C). (**D**) Relationship between tissue necrosis at 23°C (day 4) and maximum monthly mean (MMM) sea surface temperature, surface nitrate and phosphate concentrations, averaged across each population’s sampling sites. Points are population means (± 95% CI) and lines least-squares regressions with 95% confidence bands. R and q are Pearson correlations and Benjamini–Hochberg-adjusted p-values across populations (n = 9).

Responses to acute heat stress (23°C) differed strongly between the nine populations assayed for heat tolerance, whereas differences under milder heat stress (20°C) were weaker and inconsistent (Fig. 4A–C; Table S18). At 23°C, populations differed in F_v_/F_m_ decline rate (F_8,16_ = 11.19, p < 0.001), mortality on day 6 (χ^2^_8_ = 48.56, p < 0.001) and tissue necrosis on day 4 (F_8,16_ = 5.83, p = 0.0014). Southeast Tasmanian populations were the least heat tolerant, with F_v_/F_m_ declining about 1.4 times faster than in the remaining populations (0.15–0.19 vs 0.10–0.15 day⁻¹), 71–100% tissue necrosis and 90–100% of disks dead, compared with 16–38% and 16–53% elsewhere. St Helens was the most heat tolerant population, with the lowest tissue necrosis. At 20°C, only mortality differed between populations (χ^2^_8_ = 17.91, p = 0.022).

Across the nine populations, tissue necrosis at 23°C decreased with maximum monthly mean (MMM) sea surface temperature (r = −0.74, q = 0.039) and marine heatwave maximum intensity (r = −0.69, q = 0.047), but increased with nitrate (r = 0.77, q = 0.039) and phosphate (r = 0.76, q = 0.039; Table S19, Fig. 4D, S19). Temperature and nutrient concentrations co-varied across sites (|r| = 0.76–0.99). Mortality also decreased with MMM (r = −0.80, q = 0.0495), whereas no environmental associations were significant for any metric at 20°C (Fig. S19, Table S19).

### Genome-wide association study (GWAS)

GWAS of tissue necrosis under heat stress identified 35 suggestive SNPs (p < 10⁻⁵; 26 at 23°C and 9 at 20°C), two of which passed the false discovery rate (FDR) threshold (q < 0.05), both at 23°C (Fig. 5A, Table S20). LD clumping grouped candidate SNPs into 28 loci on 19 scaffolds (21 at 23°C, 7 at 20°C). Nearly half of the loci (13/28) were within genes. The strongest signals at 23°C were an intergenic locus (q = 0.008) and a locus in a Regulator of Chromosome Condensation 1 (RCC1) gene (g13776; q = 0.021). Genomic inflation was negligible at both temperatures (λ = 1.02–1.03; Fig. 5B). Genome-wide SNP heritability of tissue necrosis was 0.59 (95% CI 0.27–0.92) at 20°C and 0.25 (0.00–0.58) at 23°C.

**Figure 5.**
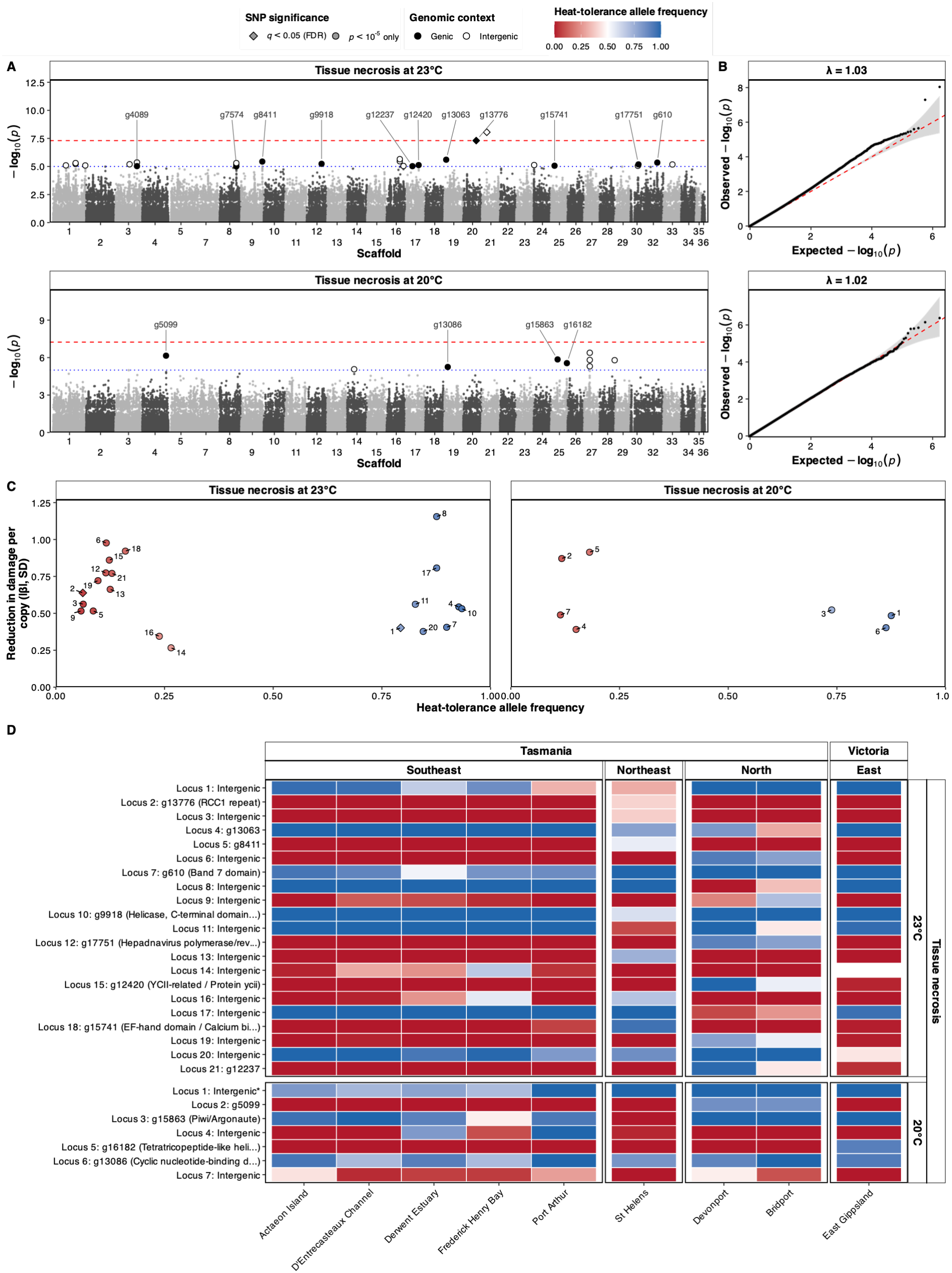
Genome-wide association study (GWAS) of tissue necrosis under heat stress in Australian giant kelp. (**A**) Manhattan plots of univariate linear mixed-model association tests (*GEMMA*) for tissue necrosis at 23°C (top) and 20°C (bottom), showing −log₁₀(p) of each SNP relative to its position on scaffolds 1–36. The red dashed line marks the false discovery rate (FDR) threshold (Benjamini–Hochberg, q < 0.05) and the blue dotted line the suggestive threshold (p < 10⁻⁵). Genic SNPs are labelled with their gene ID (one label per gene, at its most significant SNP). (**B**) Quantile–quantile plots of observed against expected −log₁₀(p), with the null expectation (red dashed line), its 95% interval (grey band) and the genomic inflation factor (λ). For display, SNPs with p > 0.01 were thinned (10% shown in **A**, 5% in **B**). (**C**) Effect of the heat-tolerance allele, the allele associated with lower tissue necrosis, relative to its frequency for the lead SNP of each locus (LD clumping, r² > 0.2 within 250 Kbp), numbered as in **D** and Tables S20–S21. The effect (|β|) corresponds to the reduction in rank-based inverse-normal transformed necrosis, in standard deviations, per copy of the heat-tolerance allele. Diamonds mark lead SNPs passing the false discovery rate (FDR) threshold and circles suggestive SNPs. (**D**) Frequency of the heat-tolerance allele in each population at each locus, with populations grouped by state and region. A locus was considered to segregate in a population when the heat-tolerance allele frequency was between 0.05 and 0.95. In **C** and **D**, colour reflects the heat-tolerance allele frequency, from red (0) through white (0.5) to blue (1). Loci are labelled with the gene containing the lead SNP and its annotation and asterisks mark intergenic loci within 10 Kbp of a heat or oxidative stress candidate gene.

At 23°C, most associations reflected variation between rather than within populations (Fig. 5C–D, S20; Table S21). Seven loci segregated only in the north Tasmanian populations (Devonport and Bridport). Seven further loci segregated in only one or two other populations, five of them exclusive to St Helens, including the RCC1 locus. The remaining seven loci segregated within 3–5 populations.

At 20°C, where tissue necrosis did not differ between populations, one locus segregated only in north Tasmania (g5099) and another, in a tetratricopeptide repeat gene (g16182), only in East Gippsland. The other five loci segregated within 2–7 populations. At a locus in a putative Argonaute gene (g15863), the heat-tolerance allele was absent at St Helens, at intermediate frequency (0.46–0.93) in three southeast Tasmanian populations and fixed or nearly fixed elsewhere (Fig. 5D, Table S21).

### Genotype-environment association (GEA) analysis

GEA analysis identified adaptive variation linked to sea surface temperature (SST) variables (maximum, mean), salinity, nitrate, phosphate, current velocity and photosynthetically available radiation (PAR; Fig. 6). Together with population structure and geography, these seven environmental predictors explained 83% of the variation in site allele frequencies. Environment alone explained 13.2%, population structure 8.1% and geography 3.5%, while 58.3% was shared, reflecting strong collinearity between environment and population structure (Fig. S21).

**Figure 6.**
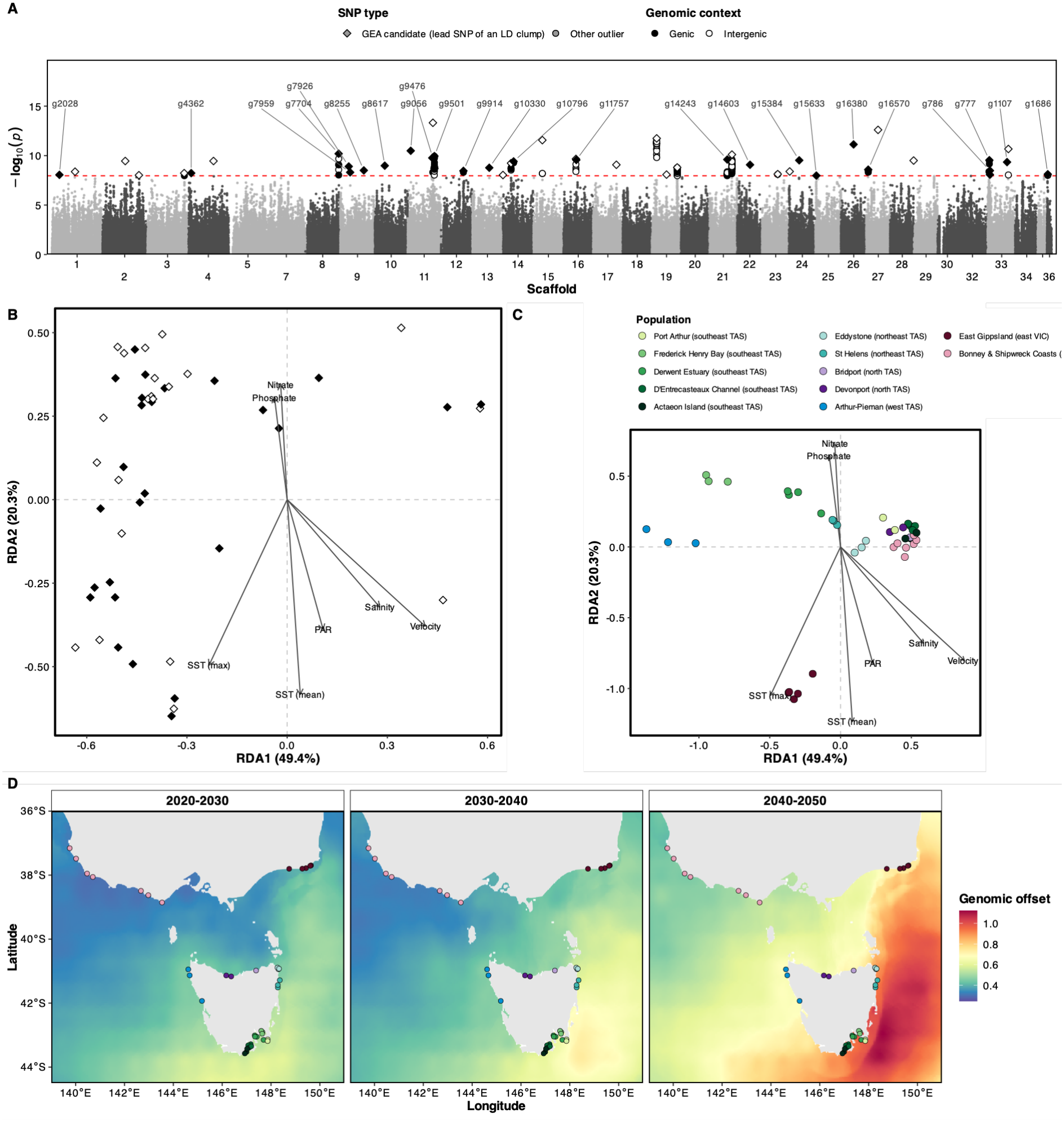
Environmental signatures of local adaptation in Australian giant kelp. (**A**) Genome scan of genotype–environment associations, showing −log₁₀(p) of each SNP’s association with the environment in a partial redundancy analysis (RDA) conditioned on population structure, along autosomal scaffolds 1–36. The red dashed line indicates the Bonferroni threshold (p < 1.09 × 10⁻⁸, α = 0.01). Candidates, the lead SNPs of LD clumps (r² > 0.2 within 250 Kbp), are shown as diamonds and other outliers as circles. Candidates within 10 Kbp of a gene are labelled with its gene ID. (**B, C**) RDA of the candidate SNPs constrained by the seven retained environmental predictors, showing (**B**) candidate SNPs, shaded as in **A**, and (**C**) sampling sites coloured by population, with symmetric scaling. Arrows show predictor loadings on the first two constrained axes (% of constrained variance in brackets). (**D**) Genomic offset under an intermediate emissions scenario (SSP2-4.5) for 2020–2030, 2030–2040 and 2040–2050, calculated as the eigenvalue-weighted Euclidean distance between present-day (2010–2020) and predicted future adaptive genetic composition. Higher values indicate a greater predicted mismatch between current genetic composition and future conditions. Points mark sampling sites coloured by population. SSP = shared socioeconomic pathway, SST = sea surface temperature, PAR = photosynthetically available radiation.

A partial RDA (pRDA) conditioned on population structure identified 266 outlier SNPs (p_Bonferroni_ < 1.09 × 10⁻⁸), clumped to 47 candidate loci on 25 scaffolds (Fig. 6A, Table S22). None were among the 5,169 outlier SNPs detected by a RDA without population structure correction. One candidate locus on scaffold_24 was ∼1 Kbp of an intergenic GWAS candidate locus (locus 14). Thirty-three candidate loci loaded most strongly on the third pRDA axis (15% of constrained variance), associated with current velocity and maximum SST, and 14 on the second pRDA axis (17.6%), associated with PAR and nitrate (Table S23). Twenty-six loci were genic, including two within a heat shock transcription factor gene.

An RDA of the 47 candidates constrained by the seven predictors summarised adaptive variation (Fig. 6B–C). RDA1 (49.4% of constrained variance) contrasted higher salinity and current velocity with maximum SST, separating Arthur-Pieman, Frederick Henry Bay and Derwent Estuary from all other sites. RDA2 (20.3%) contrasted the warmer waters of East Gippsland with nutrient-rich sites in Tasmania, South Australia and west Victoria.

Genomic offset, projected from the adaptively enriched RDA using the six predictors with future layers (all but PAR), averaged 0.45 in 2020–2030 under SSP2-4.5 (range 0.29–0.55 across sites; Fig. 6D, S22, Table S24). Offset increased slightly between decades under SSP1-1.9 (0.51–0.57), while rising sharply by 2040–2050 under SSP2-4.5 (0.8, 0.42–1.06) and SSP5-8.5 (0.81, 0.34–1.02). Offset was highest in southeast Tasmania, reaching 0.98–1 at Frederick Henry Bay and Port Arthur under SSP5-8.5 in 2040–2050, while lowest on the mainland (0.47 at Bonney & Shipwreck Coasts, 0.69 at East Gippsland).

## Discussion

We provide the first range-wide genomic baseline for Australian giant kelp, characterising population structure, connectivity, genetic health and adaptive capacity. Australian giant kelp are finely structured, with 40 sampling sites resolving into 12 populations with limited connectivity. Most southeast Tasmanian populations retain high genetic diversity and large effective population sizes, yet were the least heat tolerant and face the greatest projected climate mismatch. Four populations (Port Arthur, Bridport, Devonport and Arthur-Pieman) appear at risk of genetic erosion. These findings reveal a trade-off between genetic health and climate exposure that restoration will need to navigate when sourcing broodstock (Fig. 7). Mainland populations are a notable exception, combining the lowest projected genomic offset, possibly buffered by upwelling, effective population sizes above the long-term adaptive threshold and, where assayed, greater heat tolerance.

**Figure 7.**
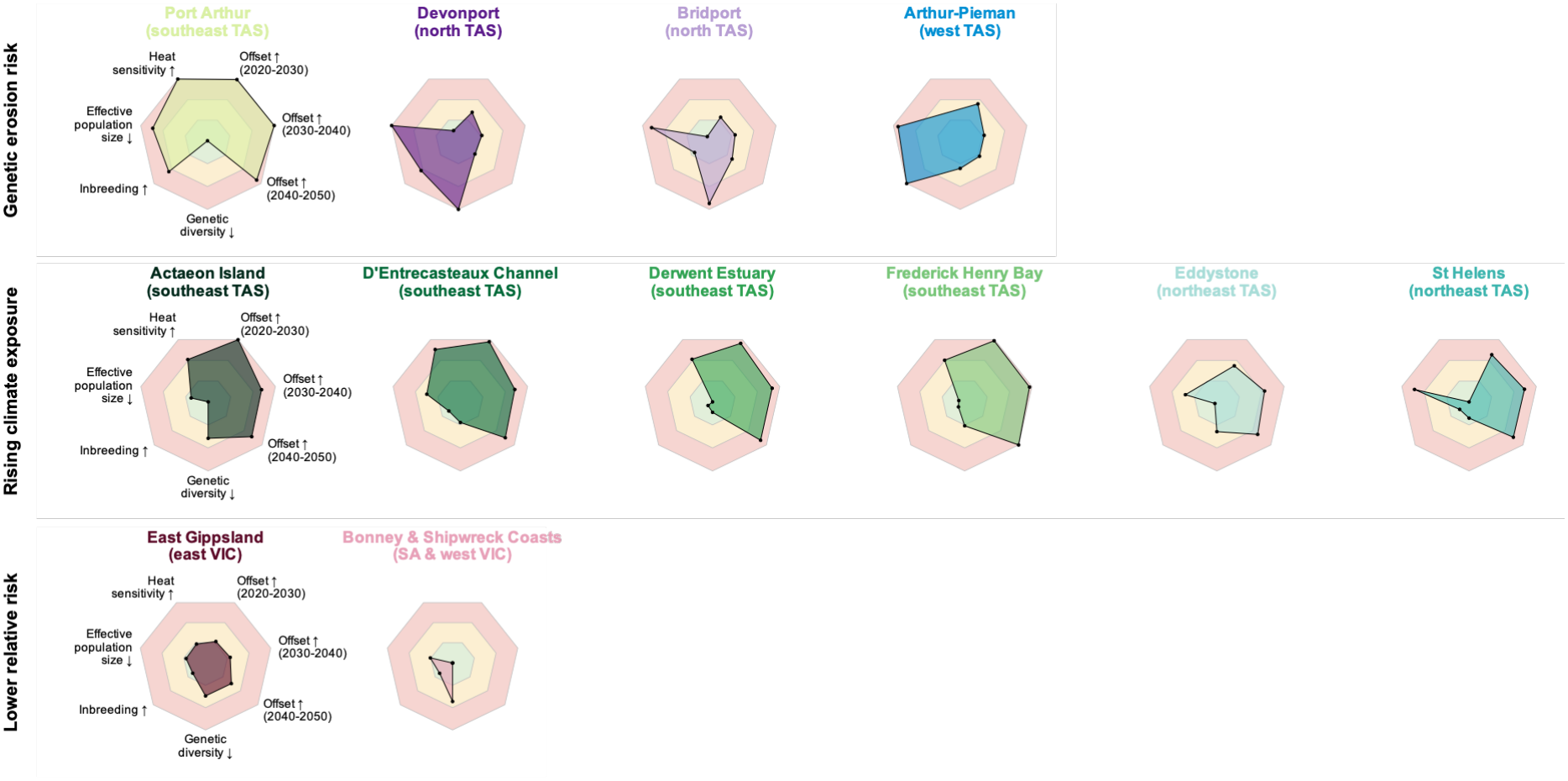
Relative risk profiles of Australian giant kelp populations. Each axis is rescaled from 0 to 1 across the 12 populations, so the outer edge of every radar represents the highest relative risk. Arrows show whether high (↑) or low (↓) values of a metric are plotted outwards. Background shading represents lower (centre, green) to higher risk (edge, red). The axes are genomic offset under SSP2-4.5 for 2020–2030, 2030–2040 and 2040–2050, genetic diversity (nucleotide diversity, π), inbreeding (median F_ROH > 100 Kbp_), effective population size (contemporary N_e_, log_10_-transformed) and heat sensitivity (tissue necrosis at 23°C). Gaps on the heat sensitivity axis mark the three populations not assayed for heat tolerance. The top row groups populations at risk of genetic erosion, with a mean score of at least 0.5 across genetic diversity, inbreeding and effective population size. The middle row groups populations facing rising climate exposure, with a mean score of at least 0.5 across the three genomic offset axes. The bottom row shows the remaining populations, at lower relative risk. Polygon shading follows population colour scheme from previous figures.

Genetic differentiation was substantial among Australian populations, particularly between regions, as in North American giant kelp^14^. Sourcing restoration stock by population rather than region would avoid the unintentional use of divergent stock, especially outside southeast Tasmania, where differentiation was weakest. Population structure was finer in Tasmania than along the mainland, possibly reflecting its embayed coastline or the loss of intermediary forests^22^.

Fine-scale population structure, high genetic differentiation and the absence of detectable migration indicate limited gene flow. This is consistent with the dispersal biology of giant kelp, which release zoospores that mostly settle within metres of the parent sporophyte^71^ and gene flow between distant forests relies on sporadic rafting of fertile sporophytes^72^. Hence, once a population disappears, its unique genetic diversity is lost for good, reinforcing the urgent need to protect and biobank remnant forests. Limited gene flow also means that inbred populations are unlikely to be rescued naturally. Assisted gene flow, the deliberate movement of individuals or gametes between populations^73^, therefore appears well suited to genetic rescue and to increasing the adaptive potential of Australia’s giant kelp^74^, provided outbreeding depression between differentiated populations is first assessed^19^. Whether the unsampled giant kelp forests of the Bass Strait islands act as stepping stones between Tasmania and the mainland remains to be tested.

Genetic risk factors were concentrated in north and west Tasmanian populations (Arthur-Pieman, Bridport and Devonport) and at Port Arthur, but reflected two distinct histories. The north and west Tasmanian populations combine low to moderate genetic diversity with inbreeding dominated by short runs of homozygosity, indicative of populations that have long remained small, corroborated by low historical effective population sizes for around a century. In contrast, the Port Arthur population presents evidence of ongoing genetic erosion, with high inbreeding levels and effective population sizes that collapsed within the last 20–25 generations. Port Arthur giant kelp are dominated by long runs of homozygosity, suggestive of recent inbreeding^75^, which coincides with the decline of eastern Tasmanian kelp canopy from 1940–2007^22^. The positive Tajima’s D of all four populations, indicating fewer rare genetic variants than expected, is consistent with reductions in population size. Prolonged genetic drift can erode standing variation and let mildly deleterious alleles accumulate^70^, as in vulnerable northeast Pacific kelp populations^14^, whereas recent inbreeding exposes deleterious recessive variants before they can be purged^76^. Both demographic histories imply an accumulating genetic load, making all four populations candidates for genetic rescue, which has consistently improved fitness in small, inbred populations^77^. The need appears most acute at Port Arthur, where erosion coincides with a high projected climate mismatch, and in north Tasmania, a coast where restoration has not yet been attempted.

Globally, Australian and Chilean giant kelp displayed two- to four-fold lower nucleotide diversity than North American giant kelp, consistent with the colonisation of the southern hemisphere from the north^69,78^, yet Australian populations were among the least inbred. Alignment to a single, divergent Australian reference genome may, however, have caused allelic dropout in East Pacific samples, inflating their inbreeding and Tajima’s D estimates^79^. A species-level pangenome will be needed for reliable range-wide comparison of giant kelp genetics.

Heat tolerance differed between populations under acute heat stress. Southeast Tasmanian populations were rapidly compromised at 23°C, whereas populations from warmer, nutrient-poor sites in east Victoria, north and northeast Tasmania were markedly more tolerant. This pattern is consistent with local adaptation to heat, as reported in giant kelp sporophytes along latitudinal gradients in the southeast Pacific^19^ and in gametophyte fertilisation thresholds in New Zealand^80^. As the assays were conducted in nutrient-depleted seawater, nutrient limitation, which reduces heat tolerance in giant kelp^54^, likely compounded heat stress, particularly for populations adapted to nutrient-rich conditions. Differences in heat tolerance may also reflect acclimatisation, as sporophytes were sampled from the field, and laboratory-reared Tasmanian sporophytes did not differ in heat tolerance between northeastern and southeastern source regions^81^. Yet, tissue necrosis displayed substantial SNP heritability at 20°C, where population responses did not differ, indicating genetic variation in heat tolerance within populations.

The genetic architecture of giant kelp heat tolerance is likely polygenic and differs between populations. With 332–353 phenotyped individuals, the GWAS detected two high-confidence loci, both under acute heat stress (23°C). One locus was within a RCC1 gene, a family reported to modulate abiotic stress responses in plants^82^. Other suggestive loci at 23°C were detected within genes from families involved in stress signalling and RNA metabolism under abiotic stress^83,84^. However, most loci at 23°C segregated in only one or two populations, likely reflecting population-specific variants rather than effects shared across the range. At 20°C, loci segregated more widely, including one within an Argonaute gene, a family that regulates stress-response genes and confers heat tolerance in plants^85^. These results extend the genetic basis of heat tolerance reported in Californian giant kelp gametophytes^18^ to adult sporophytes. This GWAS was nonetheless limited by sample size, the confounding of genetic background with population, the use of a single life stage and phenotype. Hence, the detected candidates should be validated in independent cohorts, controlled crosses and expression profiling under heat stress before informing the selection of heat-tolerant stock.

GEA candidate SNPs were associated primarily with current velocity and maximum sea surface temperature, and secondarily with light and nutrients. Only one GEA candidate was near a GWAS locus, suggesting that environmental gradients select on traits other than acute heat tolerance, although both genome scans differ in power and design. Two GEA candidates were identified within a heat shock transcription factor gene, suggesting selection on heat-stress regulation without detectable effects on acute heat tolerance in our assays. In the northeast Pacific, an isolation-by-environment pattern of giant kelp was best explained by water clarity, which extends suitable habitat to greater depths^86^. Strong population structure, which shared most of the explained variance with the environment, also limits the power of such genome-wide scans.

Genomic offset was projected to be highest off southeastern Tasmania, where the East Australian Current extension is driving rapid nearshore warming^87^, and lowest in South Australia and western Victoria, where seasonal upwelling may buffer warming^88^. Similar genotype–environment mismatches under warming have been projected for golden kelp in Western Australia^89^. Genomic offsets are, however, relative as they assume that current genotype–environment relationships reflect adaptation, while ignoring plasticity and the standing variation available for adaptation^90^. They should be treated as hypotheses to test with common-garden or transplant experiments.

Restoration of Australia’s giant kelp forests has so far proceeded largely without knowledge of the genetic health, connectivity or adaptive capacity of its source populations. Our findings support four recommendations for conservation and restoration. First, the 12 populations identified here should be adopted as provisional management units, with restoration material sourced by population rather than region. Second, all remnant populations warrant protection, as each retains distinct genetic diversity that, given limited gene flow, is unlikely to be replaced once lost. Third, the four populations at risk of genetic erosion (Port Arthur, Bridport, Devonport and Arthur-Pieman) should be prioritised for genetic rescue.

Fourth, few Tasmanian populations combine genetic health and heat tolerance, while the genetically diverse forests of southeast Tasmania are both the most heat sensitive and among the most exposed to future climate mismatch. Hence, restoration relying on local stock alone may not persist under continued warming. Building climate resilience in southeast Tasmania will likely require assisted gene flow from more heat-tolerant populations, particularly from the mainland and northeast Tasmania, once the risk of outbreeding depression between these strongly differentiated populations has been assessed. Restoring Australia’s giant kelp forests will ultimately require balancing the genetic health of source populations against the climate they will face, and this genomic baseline now provides the information to strike that balance.

## Acknowledgments

HS thanks Dr. Leon Court from the Applied Genomics Initiative (CSIRO) for his help in the whole genome sequencing effort. The authors thank Matt Lansdell, Leah Soo, Johno Rudge, Carlie Devine and Emlyn Court for all their help with sampling.

Giant kelp sampled in 2024 were collected under scientific research permits Nr. 24061 (Department of Natural Resources and Environment, Tasmania) and MR00242-1 (Department for Environment and Water, South Australia), while the remaining samples collected in 2025 were collected under scientific research permit Nr. 25097 (Department of Natural Resources and Environment, Tasmania).

## Data availability statement

All sequencing files generated in this study are deposited at NCBI’s Sequence Read Archive, under BioProject accession number PRJNA1478354, and at CSIRO’s Data Access Portal (https://data.csiro.au/collection/csiro:75328). Heat stress assay data are archived at CSIRO’s Data Access Portal (https://data.csiro.au/collection/csiro:79125).

All code needed to replicate the analyses in this study is publicly available on GitHub (https://github.com/hscharfenstein/Giant-kelp-population-genomics/tree/main).

