## Supplementary Material for "Australia’s endangered giant kelp forests face genetic erosion and rising climate exposure"

#### Supplementary Methods

##### DNA extractions

For each sample, approximately 1–2 $cm^2$ of dried tissue was transferred to a Lysing Matrix S tube (MP Biomedicals), containing 3 mm diameter stainless steel beads and 1.5 ml of pre-heated (55°C) CTAB lysis buffer (1.2 M NaCl, 20 mM EDTA, 100 mM Tris-HCl, 2% w/v CTAB, 2% w/v PVP-40, 1% w/v PEG 8,000, 1% v/v β-mercaptoethanol and 100 µg/ml Proteinase K). Two bead beating rounds (40 s at 5 m/s) were carried out using a FastPrep-24 (MP Biomedicals). The lysate was then incubated at 55°C for 1 hour, while shaking at 300 rpm and inverting every 10–15 min. The lysate was centrifuged for 5 min at 3,000 *g* and the supernatant (~1 ml) transferred to a new tube containing an equal volume of Chloroform: Isoamyl alcohol (24:1). After thorough mixing, the sample was centrifuged for 15 min at 10,000 *g* (4°C). The aqueous phase was transferred to a fresh tube and incubated with RNase A (final concentration: 80 µg/ml) for 30 min at 37°C. An equal volume of Chloroform: Isoamyl alcohol (24:1) (~900 µl) was added, mixed and centrifuged (15 min, 10,000 *g*, 4°C). DNA was precipitated by transferring the supernatant to a new tube containing 0.1 x volume (75 µl) of 3 M Sodium Acetate and 0.7 x volume (675 µl) of Isopropanol. The solution was inverted 10 times, incubated for 30 min at room temperature and centrifuged for 30 min at 10,000 *g*. The supernatant was discarded, the pellet washed with 750 µl of 70% Ethanol, centrifuged for 10 min at 10,000 *g* and supernatant discarded. Two Ethanol washes were carried out in total. The pellet was air dried for 3-5 min and re-suspended in 60 µl TE buffer.

##### All sites SNP dataset

For the Australian and Global cohorts, a SNP dataset with both variant and invariant sites was generated separately with *GATK* v4.6.2.0[1], since *GLnexus* joint calling omits invariant sites. As *DeepVariant* denotes reference-confidence blocks with a <*> symbol rather than the <NON_REF> denomination expected by *GATK*, per-sample gVCFs were first re-encoded using *BCFtools* v1.20.0. Re-encoded gVCFs were jointly genotyped across the 36 largest scaffolds using GenomicsDBImport and GenotypeGVCFs (--include-non-variant-sites). Quality filtering of the all-sites SNP dataset followed the approach described for the variant only SNP dataset, except that invariant and variant sites were filtered separately. Invariant sites were retained where the mean reference genotype quality (RGQ) was ≥20, and variant sites were restricted to biallelic SNPs with MAC ≥3, QUAL ≥30 and mean genotype quality (GQ)

≥20 (Table S5). The filtered sites were then recombined into a single VCF, from which monozygotic twins/duplicates were removed.

#### Mutation rate

We estimated a taxon-specific mutation rate for giant kelp as there is no mutation rate for this or any kelp species and the closest available proxy (the brown alga *Ectocarpus sp.* - $\mu = 4.07 \times 10^{-10}$ per site per generation) is noted as being unusually low relative to other eukaryotes[2]. Following the approach outlined by Gutenkunst et al.[3], the per-generation mutation rate was estimated as $\mu = (d \times g) / (2 \times T)$, where d is the proportion of divergent sites between two species, g is the mean generation time, and T is the divergence time in years. We estimated genome-wide sequence divergence between *M. pyrifera* (Victorian reference assembly) and *Nereocystis luetkeana* (retrieved from the Joint Genome Institute, Portal ID: *Nereocystis luetkeana* NB12FB3 v1.0), the closest relative with a publicly available genome assembly, using *Mash* v2.3[4] with a sketch size (-s) of 10,000 to improve accuracy at higher divergence. A generation time of one year, based on life history characteristics of giant kelp, was assumed for *M. pyrifera* and a divergence time of 13 million years ago was adopted based on Laminariales molecular clock analysis[5].

#### Recombination rates

Recombination rates were estimated using *ReLERNN* v2.0.0[6], which infers the per-base recombination rate from genome-wide patterns of linkage disequilibrium (LD) using a recurrent neural network. *ReLERNN* is trained on coalescent simulations of a single population[6], and pooling differentiated subpopulations inflates LD[7], so recombination rates were estimated separately for each Australian population (Australian cohort) and each East Pacific population (Global cohort). For both cohorts, the MAF-filtered dataset was used and scaffolds smaller than 10 Mbp (n = 3/34) were discarded and sites with more than 20% missing genotypes within each population were removed. To limit other influences on LD, sampling events from Australian sites sampled on more than one occasion were excluded (n = 4/40), as they could include more than one generation, along with sampling sites preventing *ReLERNN* from generating estimates (n = 3/40; Table S7). Training data were generated with *ReLERNN_SIMULATE* using the giant kelp mutation rate estimated above ($\mu = 4.73 \times 10^{-9}$ per base per generation), a generation time of one year and an upper bound on the $\rho/\theta$ ratio of 35. A recurrent neural network was then trained on these simulations (*ReLERNN_TRAIN*) and applied to the observed unphased genotypes (*ReLERNN_PREDICT*), requiring at least 50 segregating sites per window, and per-window estimates were bias-corrected against an independent set of simulations with *ReLERNN_BSCORRECT*. All steps used a fixed random seed. Per-window recombination rates (recombinations $bp^{-1}$ $generation^{-1}$) were converted to cM/Mbp ($\times 10^8$) and a length-weighted mean genome-wide rate was summarised for each population (Table S6).

Downstream analyses used each population's length-weighted mean recombination rate (Table S6), except for *GONE2*. A cohort-wide rate (the median of Australian population estimates, 1.53 cM/Mbp) was used instead for *GONE2*, which only uses scaffolds spanning at least 20 cM. For a third of Australian populations, less than half of the scaffolds (0–10 scaffolds) reached 20 cM at their population-specific rates, compared with 22/34 scaffolds (368.5 Mbp) at the cohort-wide rate. The cohort-wide rate was therefore used to estimate historical effective population size for every population and keep estimates comparable among populations.

#### Heat tolerance assays

##### *Environmental variables at sampling sites*

Daily mean sea surface temperatures (SSTs) of the surface layer (0.49 m) were retrieved from the GLORYS12V1 global ocean reanalysis (Copernicus Marine Service product GLOBAL_MULTIYEAR_PHY_001_030; 1/12° resolution, ~9 km) for 1993 to mid-2021, from the ocean grid cell nearest to each sampling site, using the *CopernicusMarine* R package. All SST-derived variables used the complete years of the record (1993–2020) as baseline. The maximum monthly mean (MMM) was calculated following the NOAA Coral Reef Watch definition, as the warmest of the 12 calendar-month mean SSTs over the baseline, without re-centring to the Coral Reef Watch reference year.

Marine heatwaves (MHWs) were detected with the *heatwaveR* R package following Hobday et al.[8], as periods of at least five consecutive days with SST above the 90th percentile of the daily climatology, with gaps of two days or less joined into a single event. The daily climatology (seasonal mean and 90th percentile threshold) was calculated over the baseline. For each site, cumulative intensity was the sum of daily SST anomalies above the climatological mean over all MHW days in 1993–2020, divided by the number of years (°C days per year). Maximum intensity was the largest daily anomaly recorded during any MHW over the same period (°C).

Monthly mean nitrate and phosphate concentrations (mmol $m^{-3}$) of the surface layer (0.5 m) were retrieved from the Copernicus global ocean biogeochemistry hindcast (product GLOBAL_MULTIYEAR_BGC_001_029; PISCES model forced by the GLORYS physics;

1/4° resolution, ~25 km). Each sampling site was attributed the values of its nearest ocean grid cell, without interpolation, averaged over 2000–2019, matching the *Bio-ORACLE* v3 baseline decades. For each population, all variables were averaged across constituent sampling sites.

#### Genome-wide association analysis (GWAS)

##### *SNP dataset and quality control*

Quality control followed Marees et al.[9] and was implemented with *PLINK* v2.0α6.12 on the MAF-filtered Australian dataset (monozygotic twins/duplicates removed), restricted to phenotyped individuals ($n = 375$). Individual heterozygosity was calculated on LD-pruned SNPs (50-SNP windows, 5-SNP step, $r^2 < 0.1$) and standardised as a z-score within each population, as baseline diversity differed among populations. One heterozygosity outlier (SRR39212870; > 3 SD above its population mean) was removed as potentially contaminated. Within the phenotyped subset, SNPs with > 10% missing genotypes or MAF < 0.05 were then removed. The final dataset comprised 875,501 SNPs and 374 samples, of which 353 and 332 samples were associated with quality-controlled tissue necrosis measurements at 20 and 23°C, respectively.

##### *Phenotypes and covariates*

The phenotypes used in the GWAS were tissue necrosis of each sporophyte’s meristematic disk on day 4 at 23°C and day 17 at 20°C (see ‘Heat tolerance assays’ section), each rank-based inverse-normal transformed across the analysed sporophytes. All models included assay year and acclimation duration (days) as fixed covariates, together with the first five principal components calculated with *PLINK* v2.0α6.12 from SNPs pruned for LD as in the population structure analyses (50-SNP windows, 5-SNP step, $r^2 < 0.1$).

##### *Association tests and heritability*

Associations were tested with univariate linear mixed models in *GEMMA* v0.98.5 using a Wald test. Within each trait's analysed individuals, *GEMMA* retained SNPs with MAF ≥ 0.05 and ≤ 5% missing genotypes (863,054 SNPs at 23°C and 865,740 at 20°C). The false discovery rate was computed separately for each GWAS across all SNPs tested. Genomic inflation was assessed with the inflation factor $\lambda$ and quantile–quantile plots. SNP heritability was estimated by restricted maximum likelihood, with its 95% confidence interval derived from the standard error (PVE ± 1.96 SE) and was considered greater than zero when the interval did not overlap zero.

##### *Loci and candidate genes*

Only loci led by a suggestive SNP ($p < 10^{-5}$) were retained and loci were numbered within each GWAS by the p-value of their lead SNP. SNPs were classified as genic (within a gene of the Victorian reference gene models) or intergenic, as no untranslated regions are annotated. Genic SNPs were assigned the functional annotation of their gene (InterPro entries, PANTHER families and GO terms from *InterProScan*). Genes potentially involved in heat stress responses were identified from predefined GO terms and annotation keywords (Table S8) and assigned to the first matching of four categories (heat shock and chaperones, oxidative stress, photosynthesis and photoprotection, and general stress response). Suggestive SNPs within 10 Kbp of such a gene were considered candidates.

#### Genotype-environment association (GEA) analysis

##### *Environmental predictors*

The *Bio-ORACLE* v3 present-day (2010–2020) layers comprised sea surface temperature (mean, maximum, minimum, range and long-term maximum), nitrate, phosphate, salinity, sea-water velocity and PAR. Layers were cropped to the southeastern Australian shelf (139–151°E, 36–44.5°S) and pixels lacking data in any layer were excluded. Values were extracted at each sampling site, or from the nearest ocean cell when a site was outside the ocean mask. Marine heatwave exposure was the annual cumulative heatwave intensity (°C-days $yr^{-1}$) over 1993–2020 (see 'Environmental variables at sampling sites'). All predictors were standardised to zero mean and unit variance, and the same scaling was applied to the environmental layers used for spatial projections.

##### *Redundancy analysis and candidate SNPs*

RDA-based analyses were implemented in *vegan* v2.7.5. Forward selection used *ordiR2step* (Pin = 0.01, 1,000 permutations, R2scope = TRUE). The number of constrained axes used in the genome scan ($K = 3$) was chosen from the scree plot of constrained eigenvalues. Outlier SNPs were grouped into loci by LD clumping with *snp_clumping* (R package *bigsnpr* v1.12.21[10]) as for the GWAS loci. Genotypes of the 621 individuals were used, with missing genotypes mean-imputed. SNPs were ranked by $-\log_{10}(p)$, and a SNP joined a more significant outlier when within 250 Kbp and in LD with it ($r^2 > 0.2$). The lead SNP of each locus was retained as a candidate. As a sensitivity analysis, the scan was repeated without structure correction. None of the clumped candidates were outliers of this scan, so all structure-corrected candidates were retained.

##### *Genomic offset*

Genomic offset was projected with the corresponding *Bio-ORACLE* v3 future layers. Only predictors with gridded present and future layers could be projected, so PAR (present-day only in *Bio-ORACLE* v3) was excluded and the adaptively enriched RDA was refitted on the remaining six selected predictors.

### Supplementary Figures

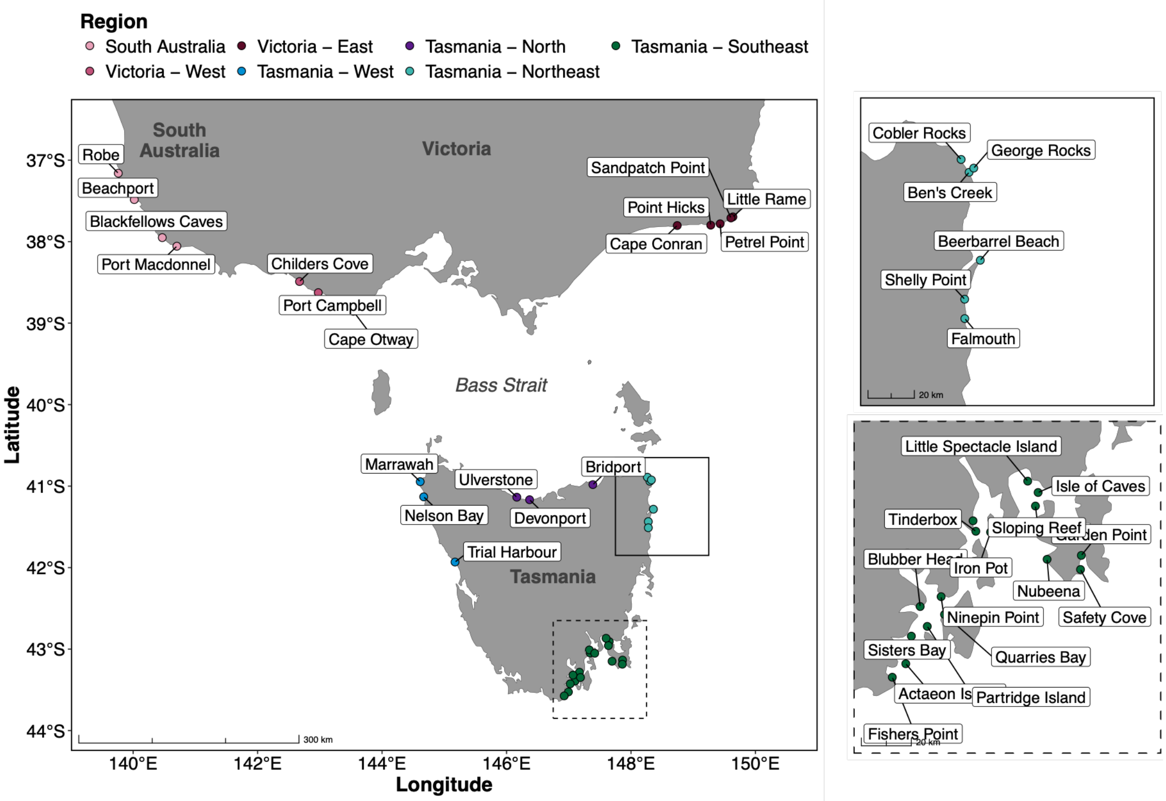


**Figure S1. *Macrocystis pyrifera* sampling sites across the Southeast Australian Shelf.** A total of 632 samples were collected from 40 sites spanning South Australia, Victoria, and Tasmania. Inset maps show sampling sites in Northeast Tasmania (top right) and Southeast Tasmania (bottom right) at higher resolution. Points are coloured by region.

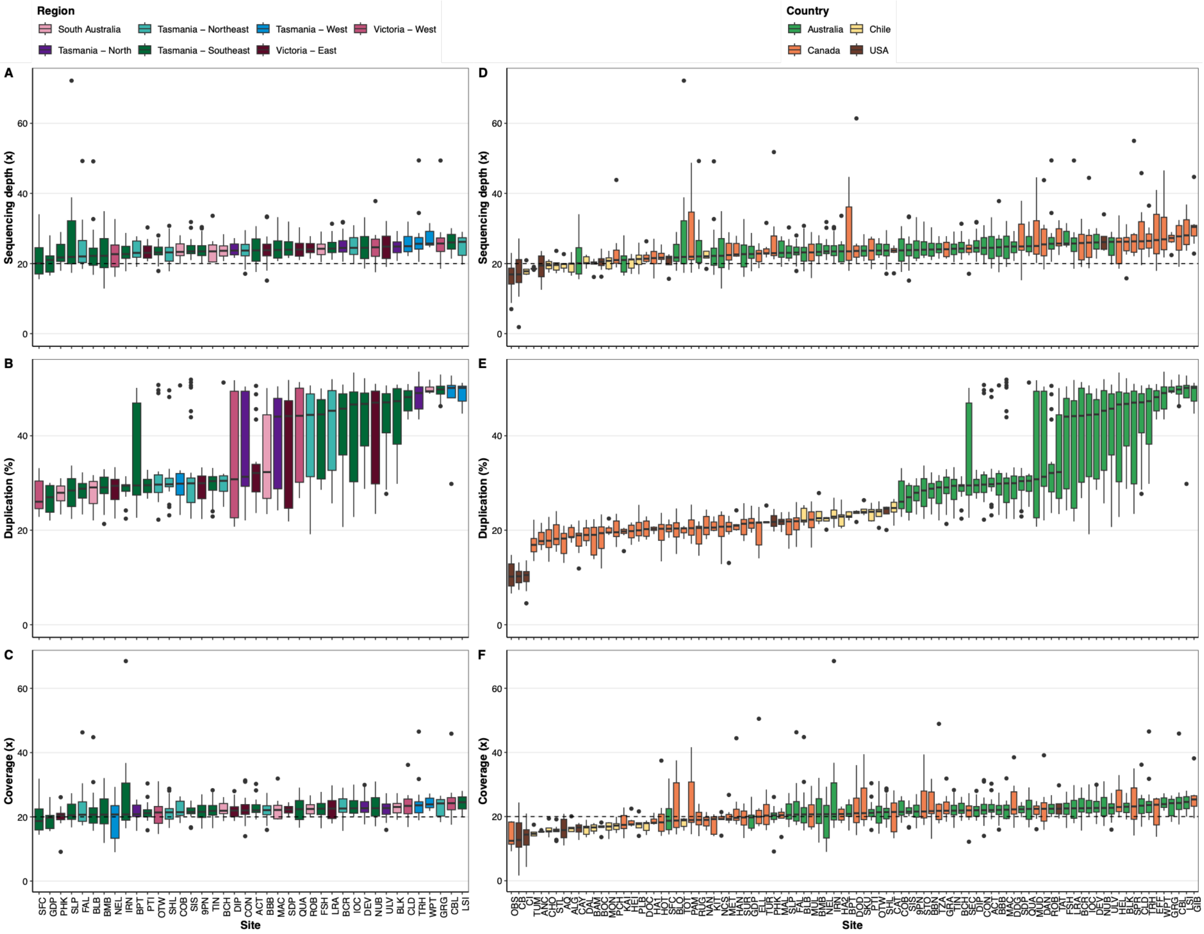


**Figure S2. Sequencing and alignment quality metrics for the Australia and Global datasets.** Boxplots show the distribution of mean sequencing depth (**A**, **D**), duplication rate (**B**, **E**), and post-alignment coverage of properly paired reads (**C**, **F**).

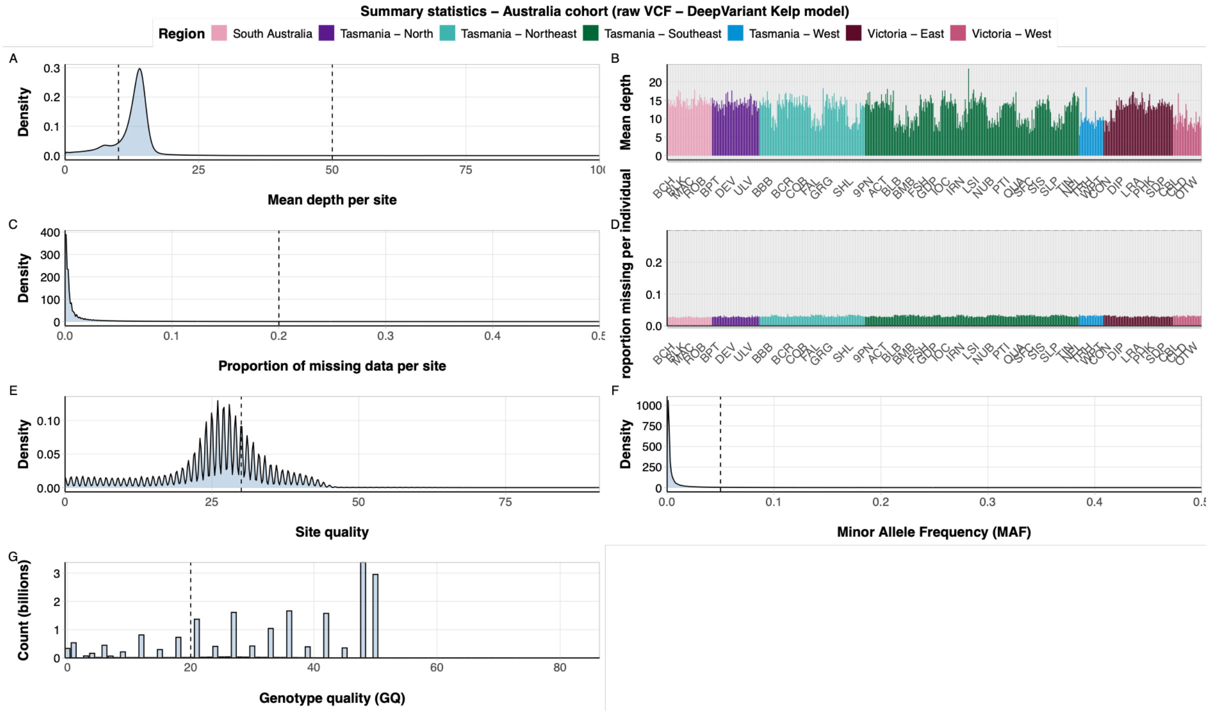


**Figure S3. Site- and individual-level quality statistics for the raw (unfiltered) Australia SNP dataset.** Density plots show mean sequencing depth per site (**A**), the proportion of missing genotypes per site (**C**), site quality (**E**) and minor allele frequency (MAF) across sites (**F**). Bar plots indicate the mean depth (**B**) and proportion of missing genotypes (**D**) per individual, and genotype quality (**G**). Dashed vertical lines indicate the filtering thresholds applied: mean minimum (10) and maximum (50) depths (**A**), maximum missingness (0.2) (**C**), minimum site quality (30) (**E**), minor allele frequency (0.05) (**F**) and minimum genotype quality (20) (**G**). Right column shows mean depth and proportion of missing genotypes per individual, ordered by site and coloured by region, and the distribution of MAF across sites, with the dashed line indicating the 0.05 MAF threshold used for the MAF-filtered dataset.

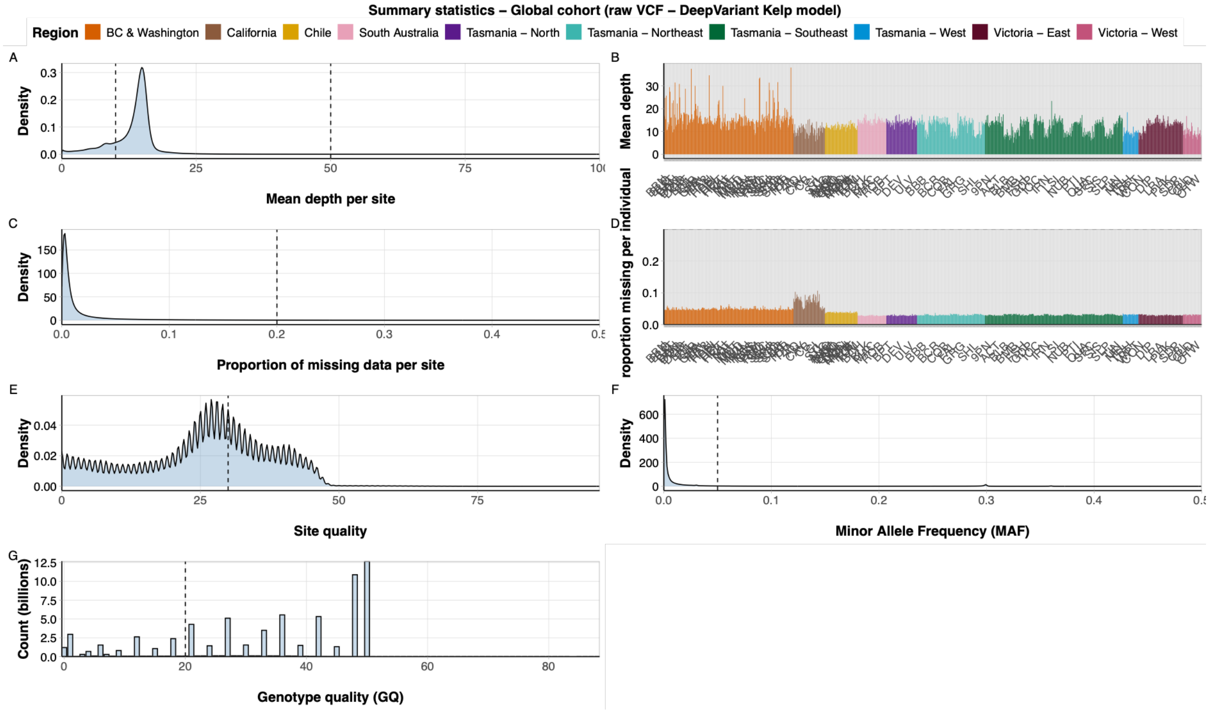


**Figure S4. Site- and individual-level quality statistics for the raw (unfiltered) Global SNP dataset.** Density plots show mean sequencing depth per site (**A**), the proportion of missing genotypes per site (**C**), site quality (**E**) and minor allele frequency (MAF) across sites (**F**). Bar plots indicate the mean depth (**B**) and proportion of missing genotypes (**D**) per individual, and genotype quality (**G**). Dashed vertical lines indicate the filtering thresholds applied: mean minimum (10) and maximum (50) depths (**A**), maximum missingness (0.2) (**C**), minimum site quality (30) (**E**), minor allele frequency (0.05) (**F**) and minimum genotype quality (20) (**G**). Right column shows mean depth and proportion of missing genotypes per individual, ordered by site and coloured by region, and the distribution of MAF across sites, with the dashed line indicating the 0.05 MAF threshold used for the MAF-filtered dataset.

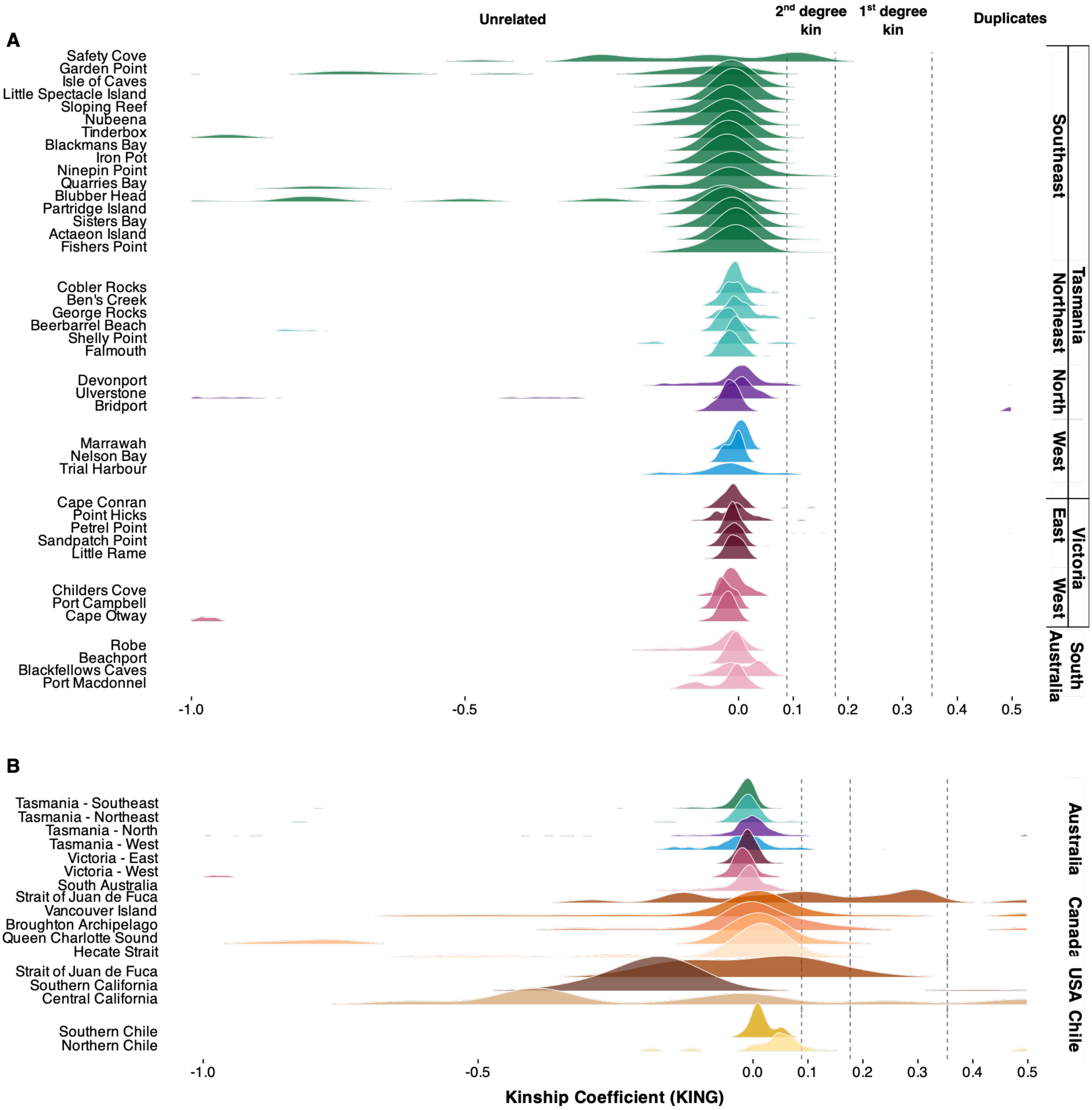


**Figure S5. Kinship between individuals sampled at the same site**. Distributions of pairwise kinship coefficients (KING-robust, *PLINK*) between individuals from the same sampling site, for (**A**) the Australian cohort, shown by sampling site and grouped by region, and (**B**) the Global cohort, with within-site pairs pooled by region and grouped by country. Dashed lines mark the lower bounds of second-degree kinship (0.088), first-degree kinship (0.177) and monozygotic twins/duplicates (0.354). Values around zero indicate unrelated individuals, and negative values indicate pairs less related than the sample average.

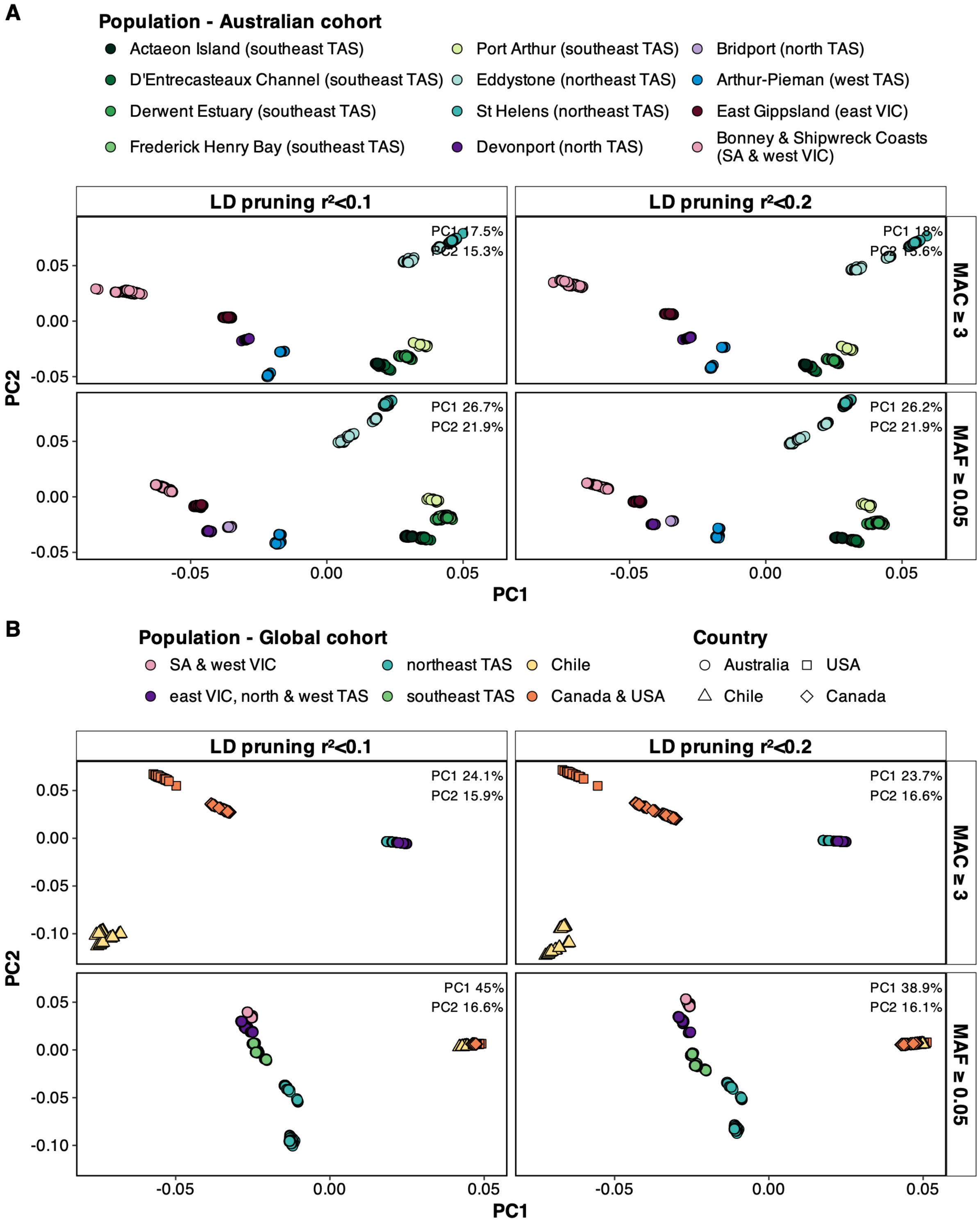


**Figure S6. Principal component analysis of the Australian (A) and Global (B) cohorts under two minor variant-filtering and two LD-pruning schemes.** Principal components were computed in *PLINK* from 620 (**A**) and 929 (**B**) individuals. Columns show SNPs LD-pruned at $r^2 < 0.1$ and $r^2 < 0.2$. Rows show variants filtered by minor allele count (MAC $\geq$ 3) and minor allele frequency (MAF $\geq$ 0.05).

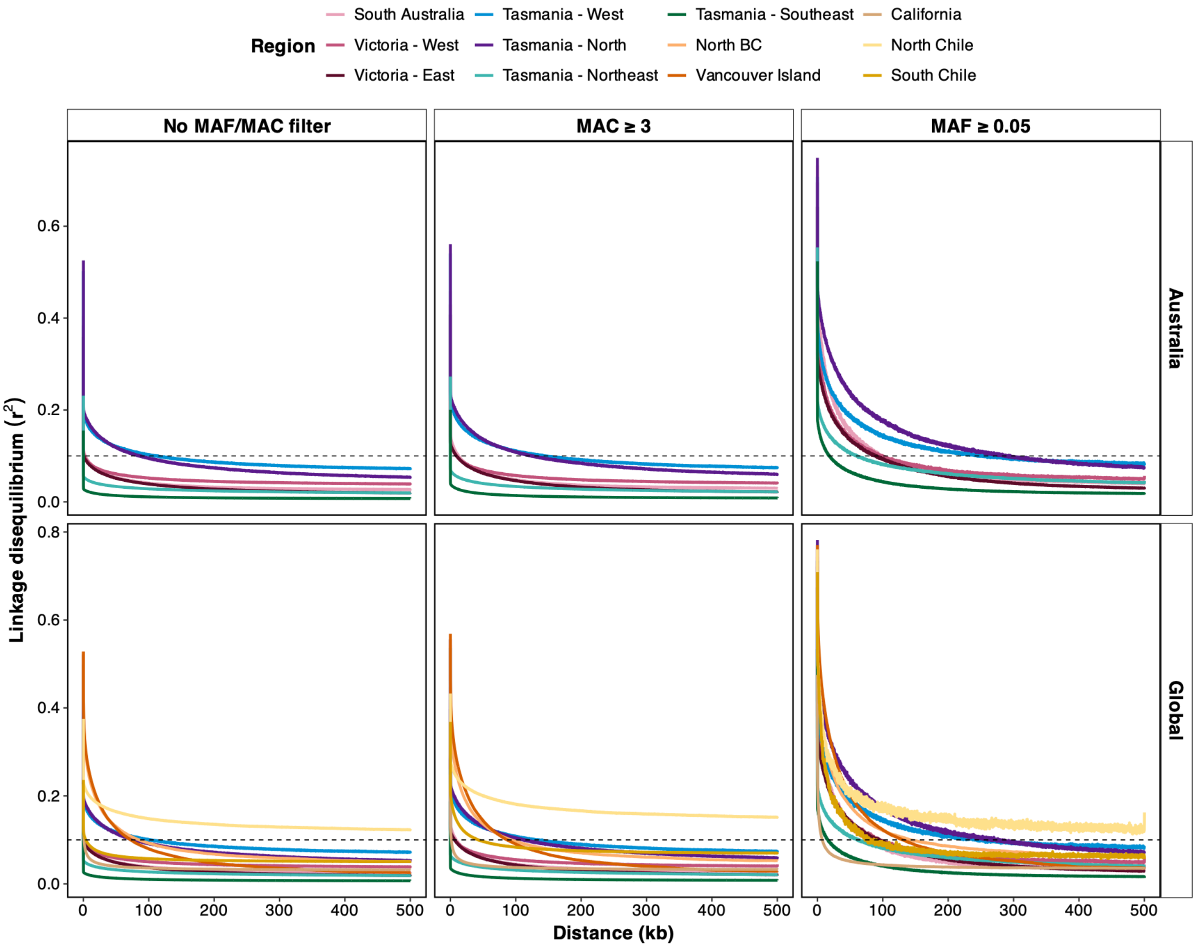


**Figure S7. Linkage disequilibrium (LD) decay curves across giant kelp sampling regions.** LD ($r^2$) between SNP pairs is plotted against the physical distance separating them (Kbp), calculated in 500 Kbp windows with *PopLDdecay*. Each coloured line represents one sampling region. Panels are arranged by cohort (rows: Australia, Global) and by rare variant filtering strategy (columns: no rare variant filter, minor allele frequency (MAF) $\geq$ 0.05, minor allele count (MAC) $\geq$ 3). The horizontal dashed line indicates $r^2 = 0.1$, the threshold used for LD pruning. Decay curves were inspected to confirm that the $r^2$ threshold of 0.1 used for LD pruning was suitable across all regions.

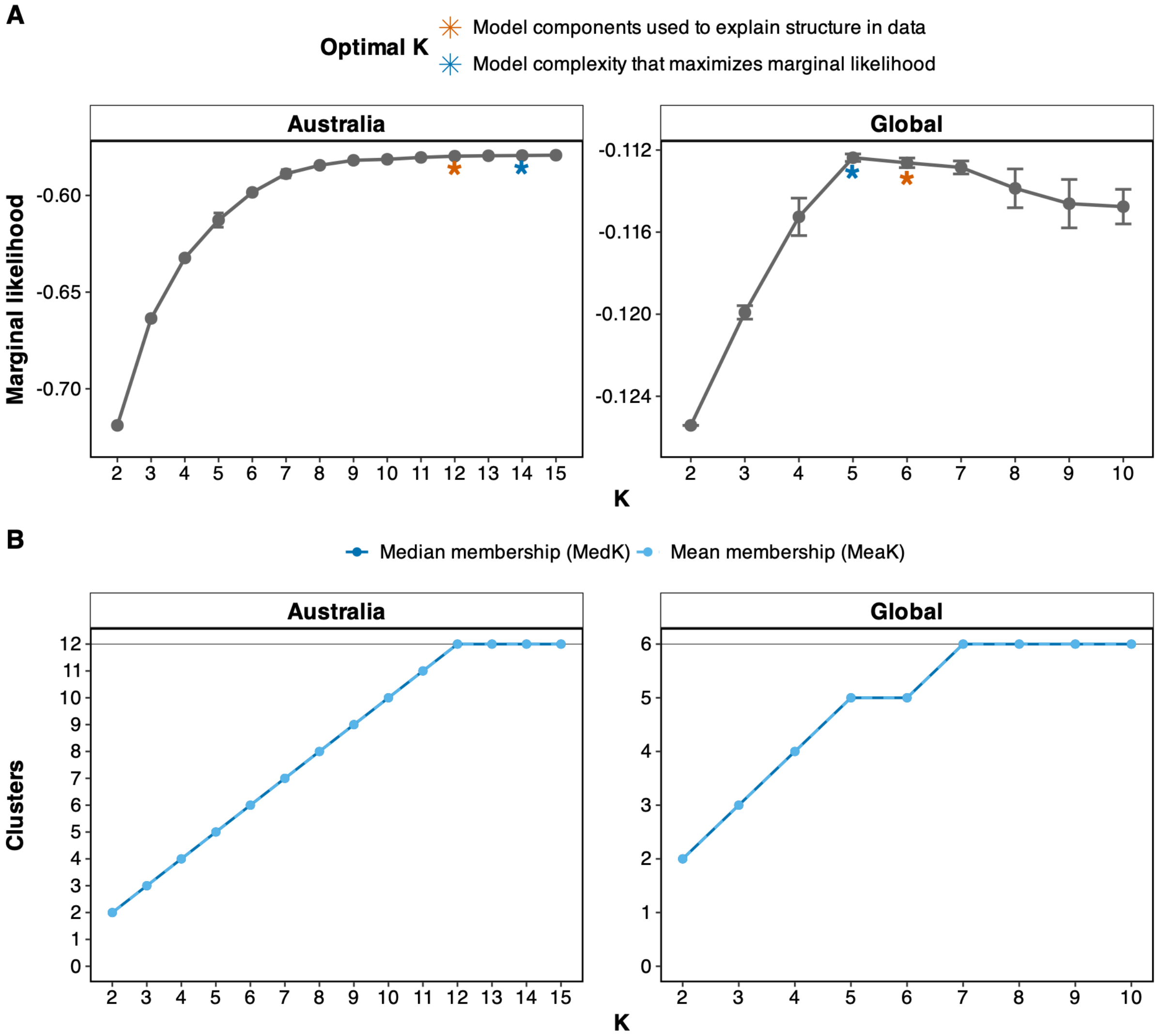


**Figure S8. Selection of the optimal number of ancestral populations (K) for *fastSTRUCTURE*.** (**A**) Marginal likelihood of *fastSTRUCTURE* runs for K = 2–15 in the Australian cohort and K = 2–10 in the Global cohort (mean ± SD across 10 iterations per K). Asterisks represent the optimal K estimated by *chooseK.py*, as the number of model components used to explain structure in the data (K = 12 for Australia, K = 6 for Global) and as the model complexity that maximises the marginal likelihood (K = 14 and K = 5). (**B**) Number of clusters with a median (MedK) or mean (MeaK) membership coefficient above 0.5 in at least one sampling site, following Puechmaille (2016). The grey line marks the resulting estimate (12 clusters, K = 12 for Australia; 6 clusters, K = 7 for Global).

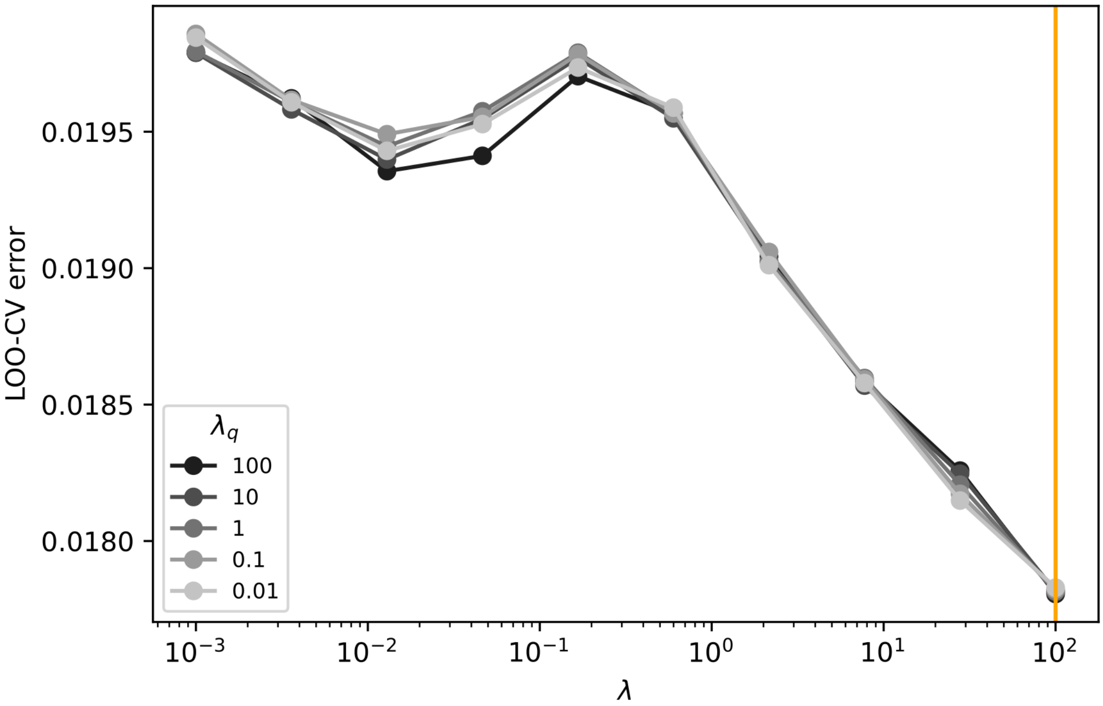


**Figure S9. Cross-validation of the *FEEMS* smoothing parameters.** Leave-one-out cross-validation (LOO-CV) error of *FEEMS* fits to the Australian cohort across ten values of the edge-weight smoothing parameter $\lambda$ ($10^{-3}$ to $10^{2}$, log-spaced) and five values of the node-variance smoothing parameter $\lambda\_q$ (0.01 to 100; grey shades). The orange line marks the $\lambda$ with the lowest CV error ($\lambda = 100$), used for the effective migration surface.

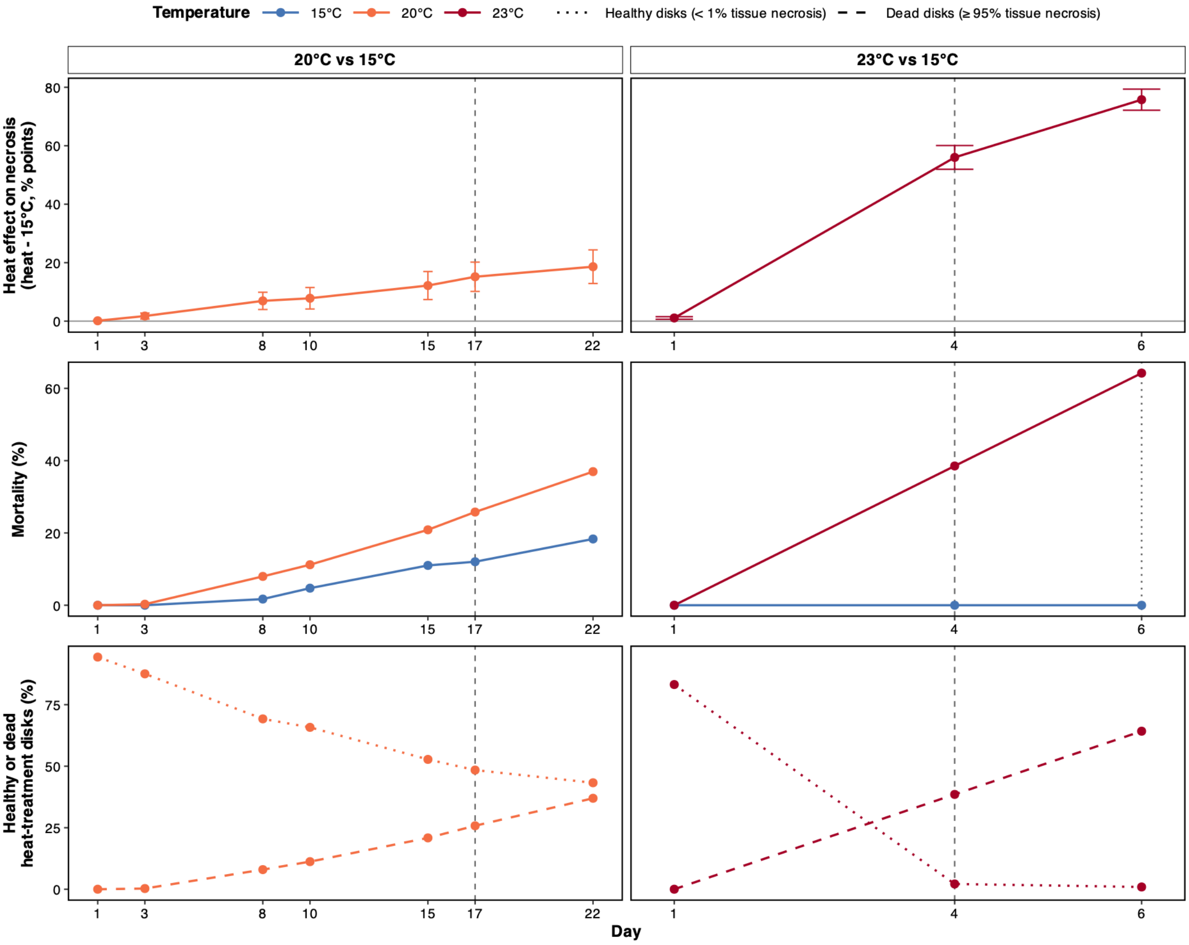


**Figure S10. Choice of the days used for the heat-tolerance phenotypes.** Each criterion is shown for 20°C (left) and 23°C (right) relative to the paired 15°C disk of the same sporophyte, on days 1–22 at 20°C and days 1–6 at 23°C. (**Top**) Heat effect on tissue necrosis, as the mean paired difference between the heat-treated and 15°C disks (percentage points; error bars, 95% confidence intervals). (**Middle**) Mortality, as the percentage of disks dead (mean $F_v/F_m < 0.01$) at 15°C and under heat. (**Bottom**) Percentage of heat-treated disks that were healthy (< 1% necrosis; dotted) or dead (≥ 95% necrosis; dashed), which carry little information for ranking individuals. Dashed vertical lines mark the days used for tissue necrosis (day 17 at 20°C, day 4 at 23°C), and the dotted vertical line the day used for mortality at 23°C (day 6). At 20°C, mortality was also scored on day 17.

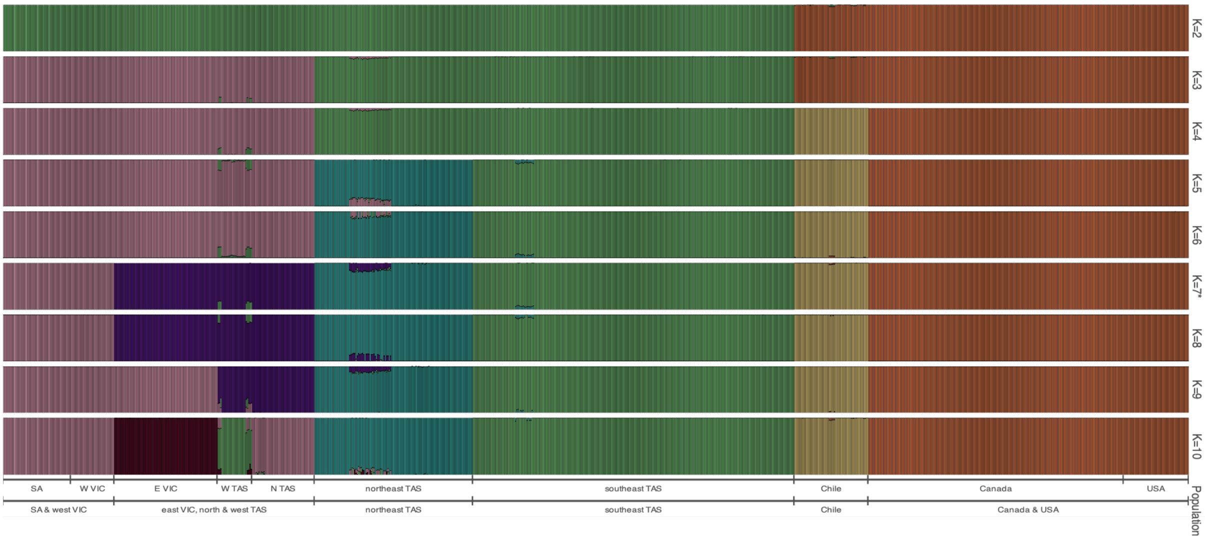


**Figure S11. *fastSTRUCTURE* ancestry proportions for the Global cohort across K = 2–10**. Each vertical bar represents one individual, partitioned into colour-coded ancestry components. Individuals are grouped along the x-axis by population, ordered from the West Pacific (South Australia → Victoria → Tasmania) to the East Pacific (Chile → Canada → USA). The optimal number of clusters (six clusters, K = 7) is indicated by an asterisk.

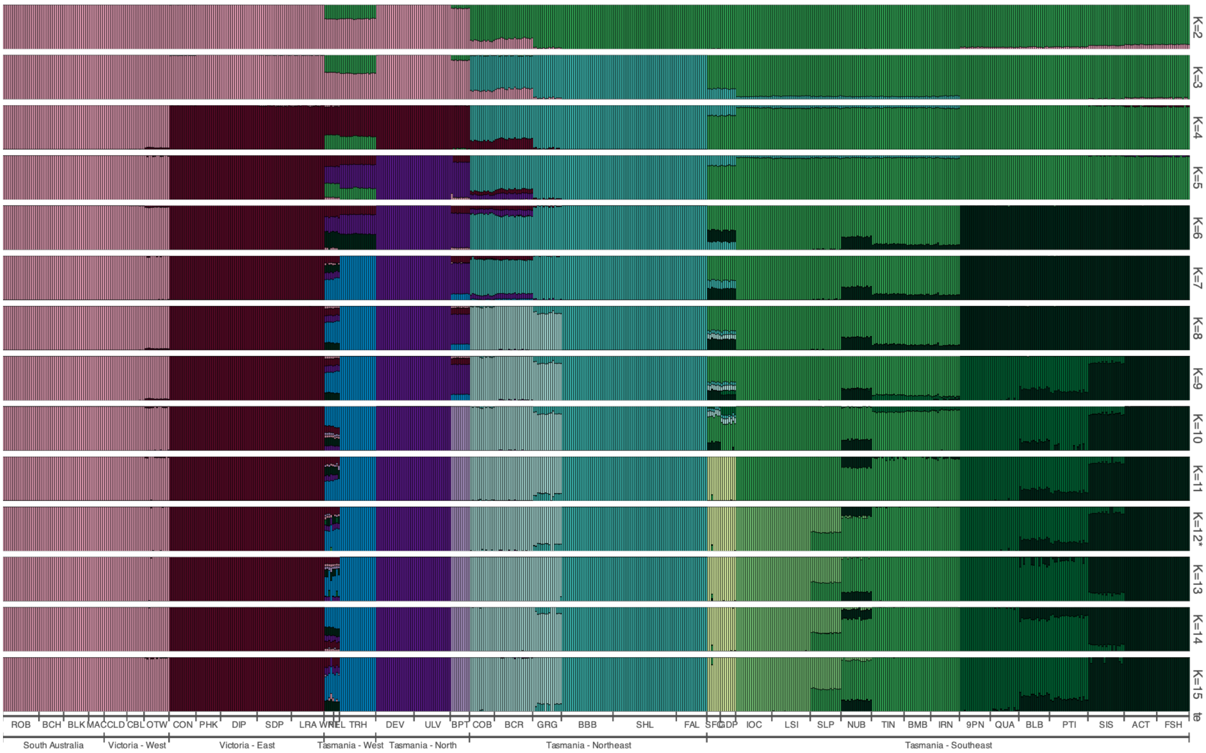


**Figure S12. *fastSTRUCTURE* ancestry proportions for the Australian cohort across K = 2–15**. Each vertical bar represents one individual, partitioned into colour-coded ancestry components. Individuals are grouped by sampling site along the x-axis, with sampling sites ordered geographically from west to east (South Australia → Victoria) and north to south (Australia mainland → Tasmania) and labelled by their three-letter site code. Regional groupings (South Australia, Victoria - West/East, Tasmania - West/North/Northeast/Southeast) are indicated below the site labels. The optimal number of clusters (K = 12) is denoted by an asterisk.

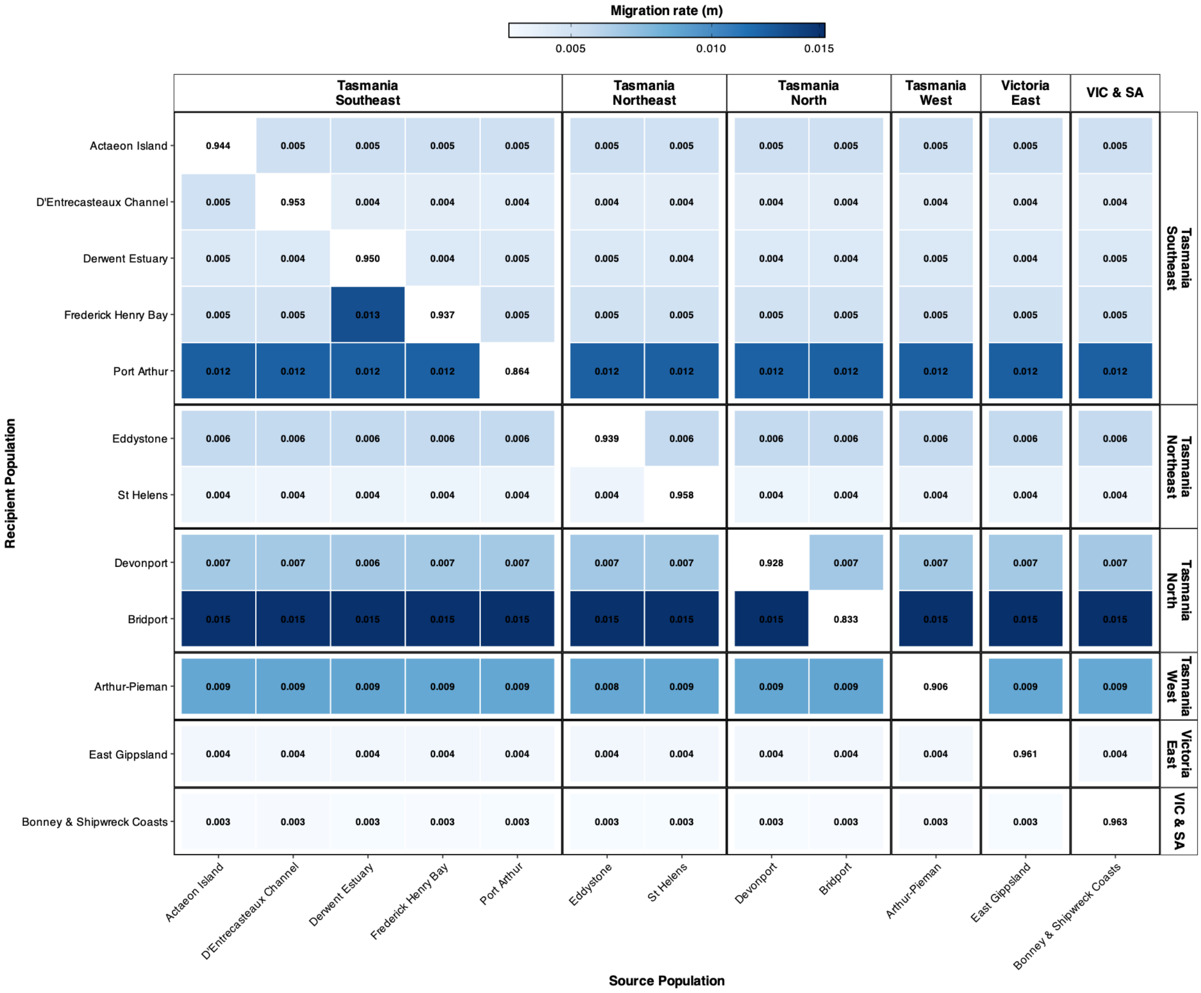


**Figure S13. Contemporary migration rates among Australian giant kelp populations, estimated with *BA3-SNPs***. Each cell represents the mean migration rate (m) across five non-overlapping subsets of 10,000 SNPs, each run as five independent MCMC chains, and represents the proportion of individuals in the recipient population (rows) derived from the source population (columns) per generation. Diagonal values are the proportions of non-migrants ($1 - \text{total immigration}$) and are excluded from the colour scale. Populations are ordered geographically and grouped by region.

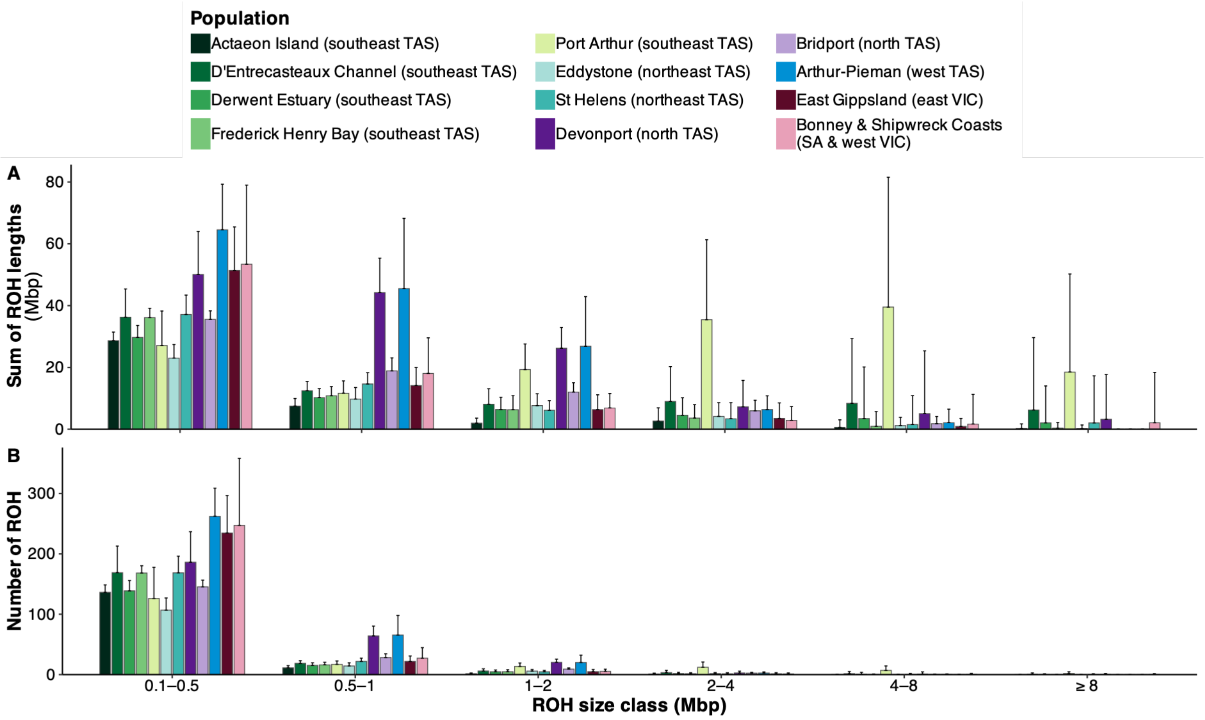


**Figure S14. Runs of homozygosity (ROH) by size class in Australian giant kelp populations.** Sum of ROH lengths (**A**) and number of ROH (**B**) per individual in six size classes (0.1–0.5, 0.5–1, 1–2, 2–4, 4–8 and ≥ 8 Mbp). Bars show population means and error bars +1 standard deviation across individuals. SA = South Australia, TAS = Tasmania, VIC = Victoria.

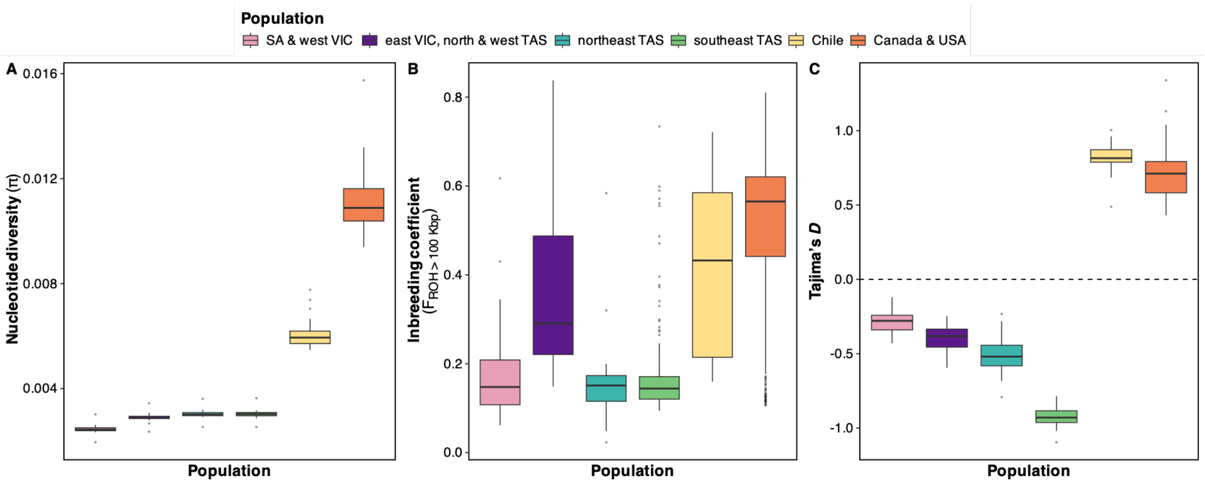


**Figure S15. Genetic diversity indicators of giant kelp populations, estimated from the Global cohort.** (**A**) Nucleotide diversity (π) was estimated with *pixy* from 10 Kbp non-overlapping windows. Boxplots show the distribution of per-scaffold/contig estimates across constituent samples. (**B**) Inbreeding coefficients ($F_{ROH > 100\ Kbp}$), estimated from runs of homozygosity (ROH) > 100 Kbp per individual with *BCFtools RoH*. Boxplots show the distribution of per sample values. (**C**) Tajima’s D was estimated with *VCFtools* from 10 Kbp non-overlapping windows. The dashed line marks Tajima’s D = 0. Boxplots show the distribution of per-scaffold/contig estimates across constituent samples.

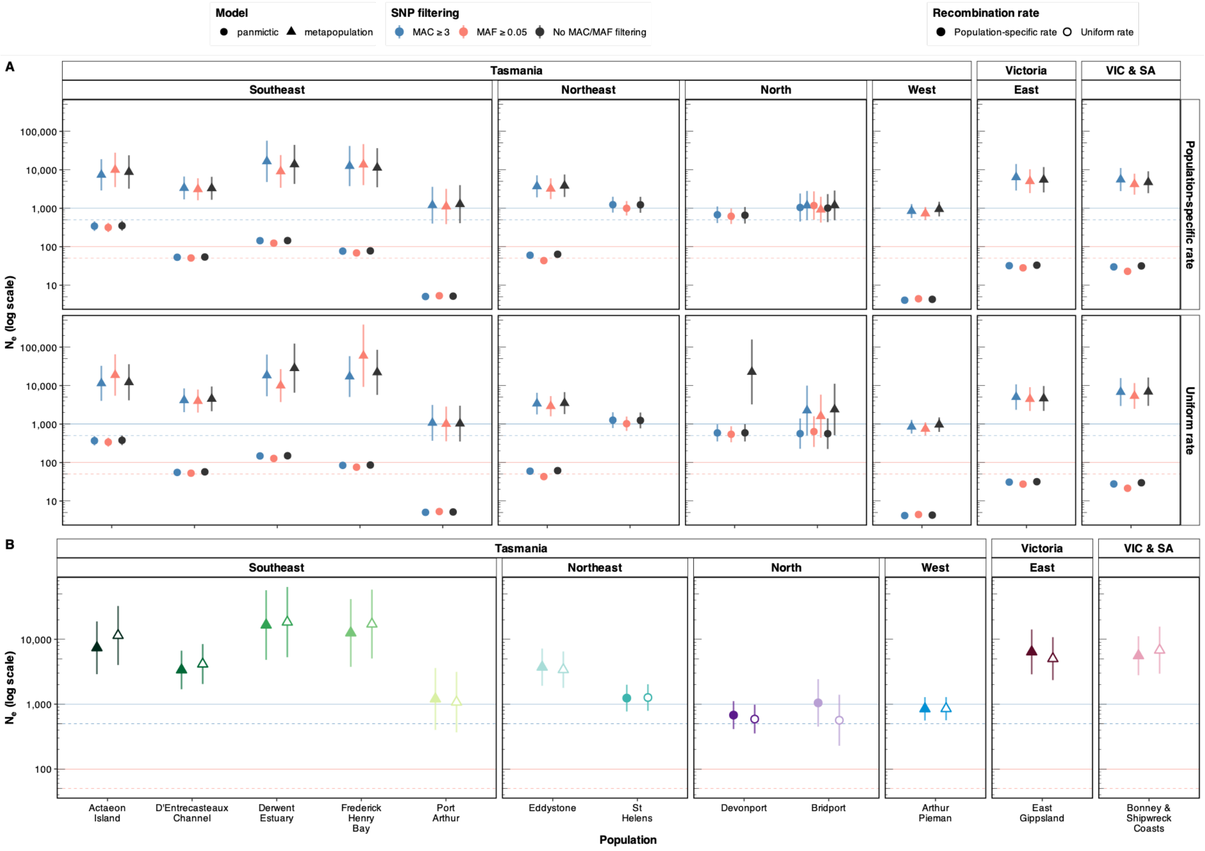


**Figure S16. Contemporary effective population size ($N_e$) estimates of Australian giant kelp**. $N_e$ was estimated using *currentNe2* under two demographic models: panmictic and metapopulation (-x). Two rare variant filtering approaches (MAF ≥ 0.05, MAC ≥ 3) were tested, alongside no rare variant filtering. Results are shown for two recombination rate assumptions: population-specific genome-wide recombination rates estimated with *ReLERNN* and a uniform cohort-wide recombination rate. Error bars represent 90% confidence intervals. Horizontal solid lines indicate the revised minimum $N_e$ thresholds for short-term inbreeding depression avoidance ($N_e = 100$) and long-term adaptive potential ($N_e = 1,000$)[11]. Horizontal dashed lines show the original thresholds ($N_e = 50$ and $N_e = 500$, respectively). $N_e$ is shown on a logarithmic scale. SA = South Australia, TAS = Tasmania, VIC = Victoria.

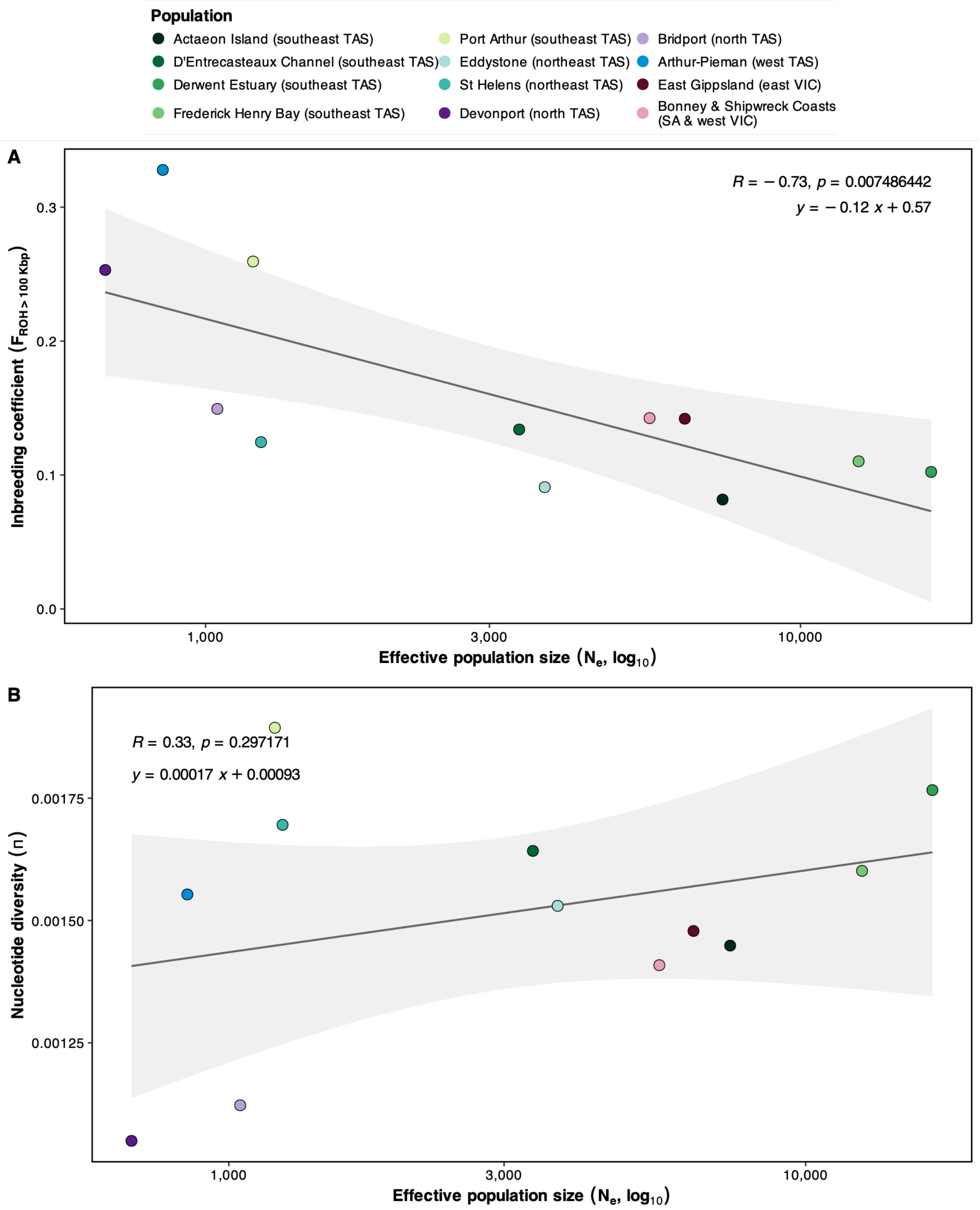


**Figure S17. Relationships between contemporary effective population size ($N_e$), inbreeding and nucleotide diversity across Australian giant kelp populations**. Correlations between $N_e$ and (**A**) the inbreeding coefficient ($F_{ROH > 100\ Kbp}$) and (**B**) nucleotide diversity (π) of each Australian giant kelp population. Each point represents the population mean. Solid lines show ordinary least-squares regressions and grey shading the associated 95% confidence intervals.

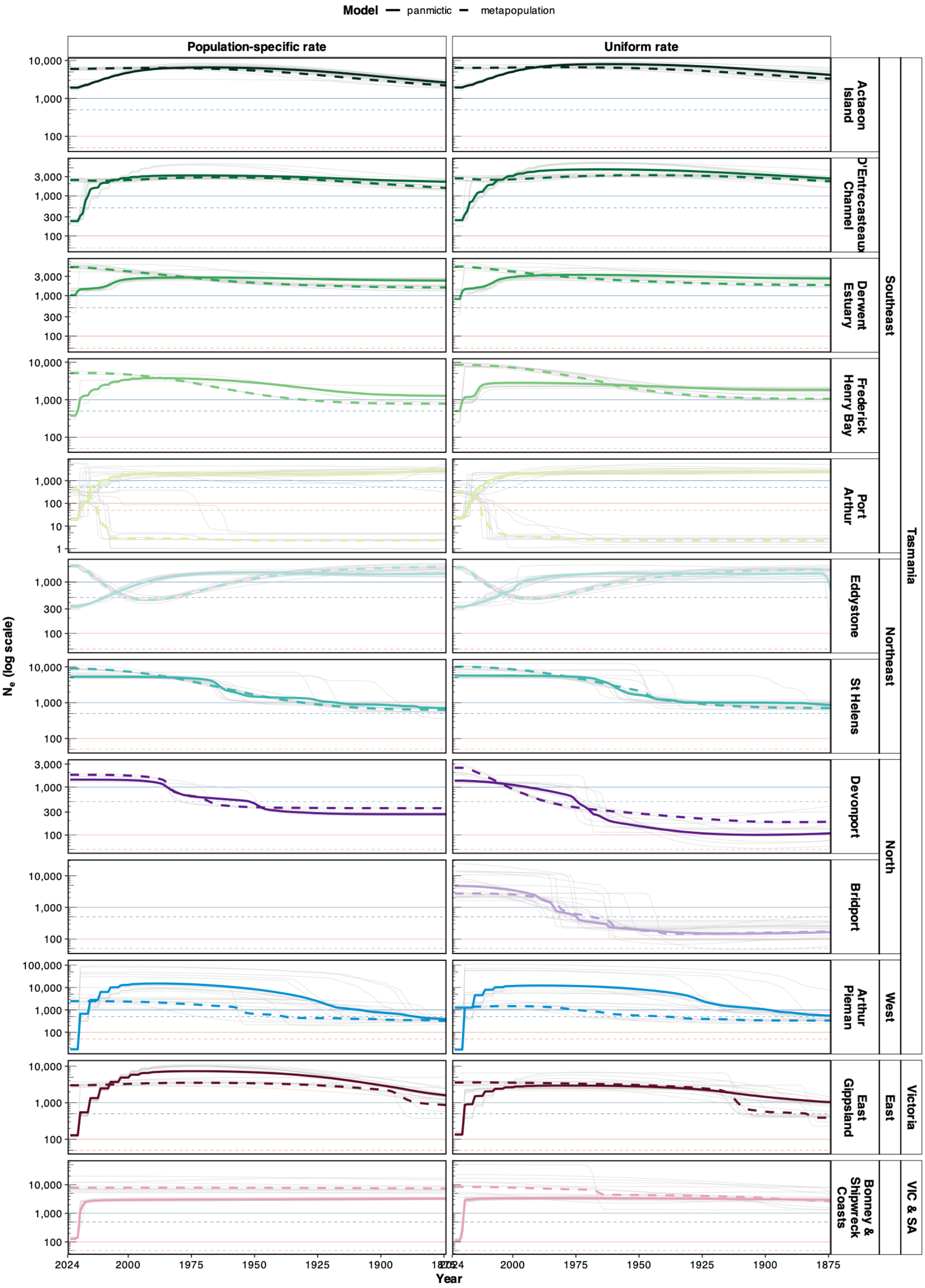


**Figure S18. Historical effective population size ($N_e$) estimates of Australian giant kelp**. Historical $N_e$ was estimated using *GONE2* under two demographic models: panmictic and metapopulation (-x). Results are shown for two recombination rate assumptions: population-specific recombination rates estimated with *ReLERNN* (left column) and a uniform cohort-wide recombination rate (right column). Grey lines represent the 10 iterations conducted for each population. The coloured lines represent the harmonic mean across all 10 iterations. Horizontal solid lines indicate the revised minimum $N_e$ thresholds for short-term inbreeding depression avoidance ($N_e = 100$) and long-term adaptive potential ($N_e = 1,000$)[11]. Horizontal dashed lines show the original thresholds ($N_e = 50$ and $N_e = 500$, respectively). $N_e$ is shown on a logarithmic scale. SA = South Australia, TAS = Tasmania, VIC = Victoria.

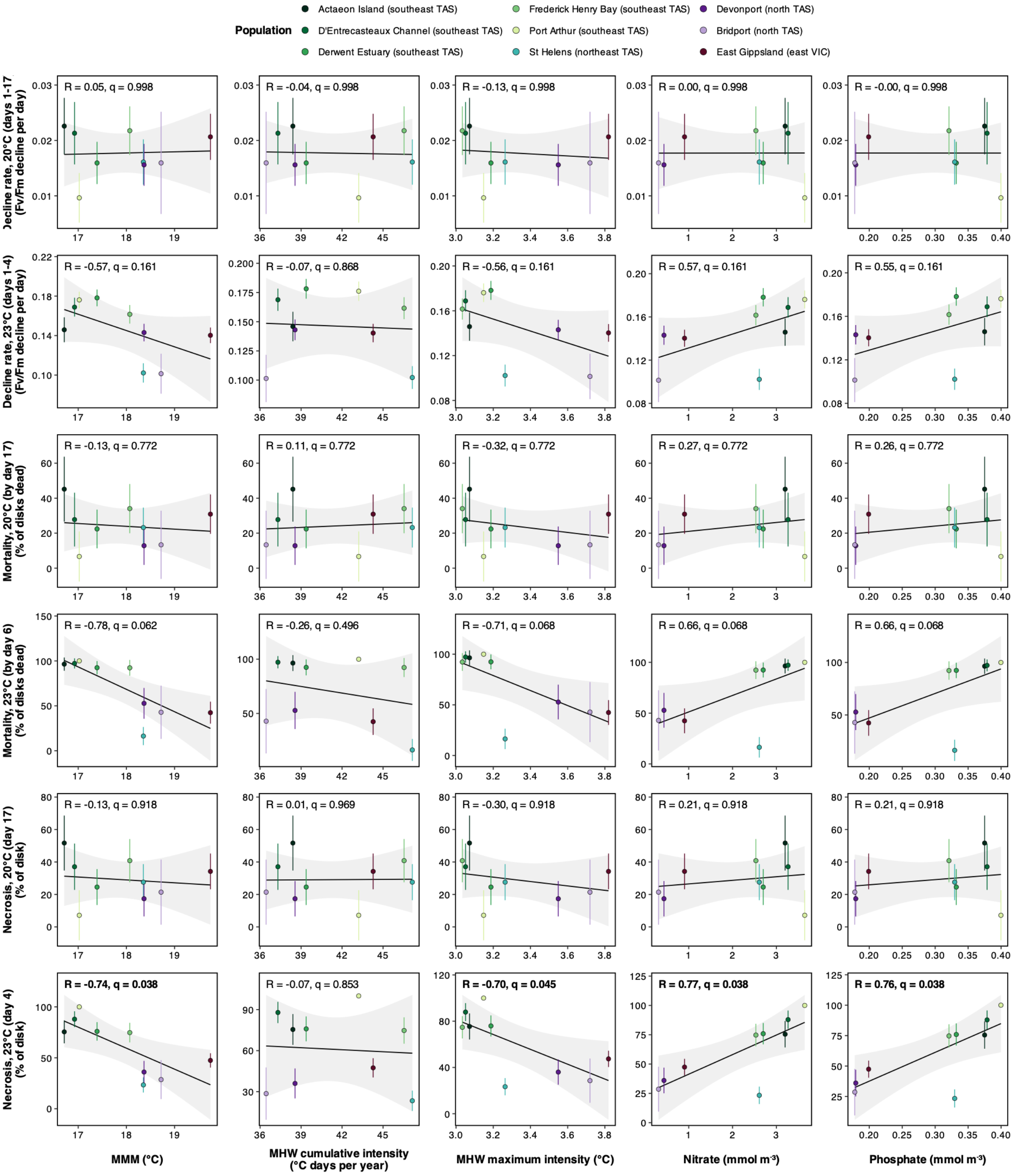



**Figure S19. Heat tolerance responses of giant kelp populations against the environment of their sampling sites**. Rows are the six heat-tolerance phenotypes of sporophyte meristematic disks at 20°C and 23°C: $F_v/F_m$ decline rate over days 1–17 at 20°C and days 1–4 at 23°C; mortality, as the percentage of disks dead by day 17 at 20°C and by day 6 at 23°C; tissue necrosis, as the percentage of disk area with $F_v/F_m < 0.1$ on day 17 at 20°C and on day 4 at 23°C. Columns are the environmental variables of the sampling sites, averaged across the sites of each population: maximum monthly mean (MMM) sea surface temperature (determined over 1993–2020), marine heatwave cumulative and maximum intensity (1993–2020), surface nitrate and phosphate concentrations (2000–2019). R and q are Pearson correlations and Benjamini–Hochberg-adjusted p-values across populations ($n = 9$).

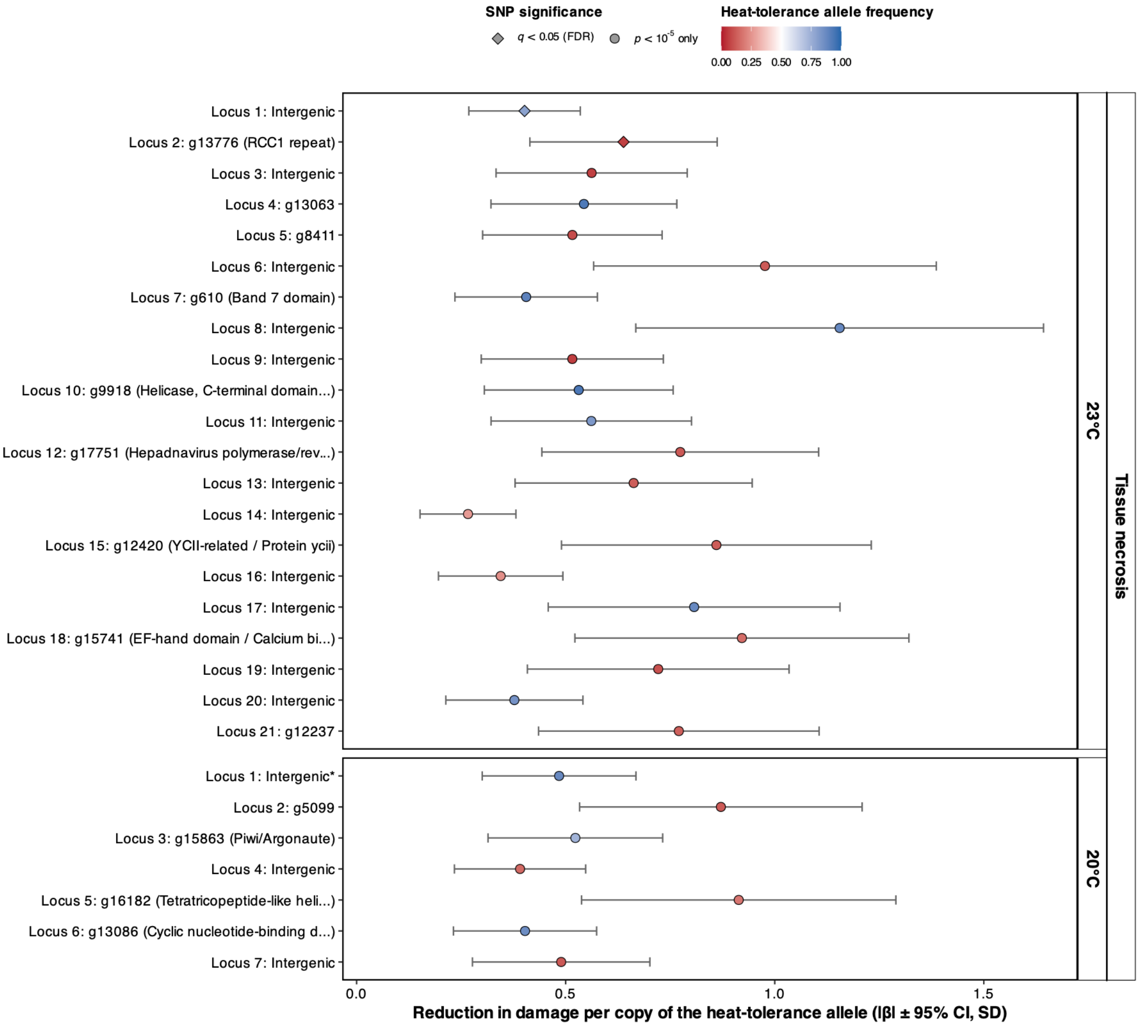


**Figure S20. Effects of the minor allele at every tissue necrosis locus identified by GWAS at 23°C and 20°C.** Each row is a locus, represented by its lead SNP after LD clumping. Loci are numbered by the p-value of their lead SNP within each temperature, as in Tables S20–21. Points show the standardised effect ($\beta$, in standard deviations of the rank-normalised phenotype per copy of the minor allele), with 95% confidence intervals. Blue indicates that the minor allele is associated with less necrosis and therefore higher heat tolerance; red indicates more necrosis and lower heat tolerance. Diamonds mark loci passing the false discovery rate ($q < 0.05$), and circles mark loci reaching only the suggestive threshold ($p < 10^{-5}$). Transparency scales with minor allele frequency. Labels give the gene ID of genic loci, with a short functional annotation where available. Asterisks mark intergenic loci within 10 Kbp of a heat or oxidative stress candidate gene.

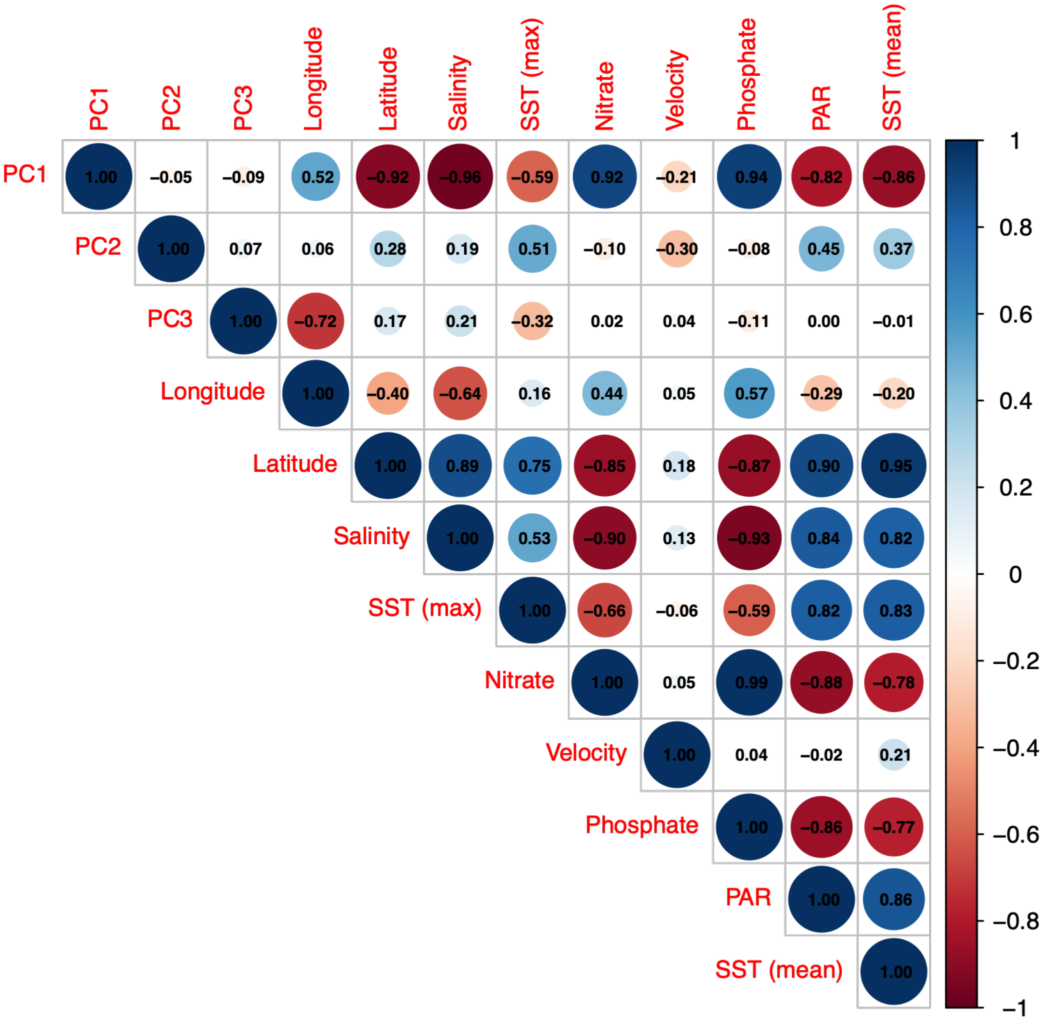


**Figure S21. Correlations among the predictors used in the redundancy analyses.** Pearson correlation coefficients, calculated across sampling sites ($n = 40$), among the first three principal components of the LD-pruned SNP set (PC1–PC3; averaged per site), geographic coordinates (longitude and latitude) and the environmental predictors retained by forward selection, listed in their order of selection. Circle size is proportional to the absolute correlation and colour indicates its sign and strength (blue = positive, red = negative), with coefficients printed in each cell. SST = sea surface temperature; PAR = photosynthetically available radiation.

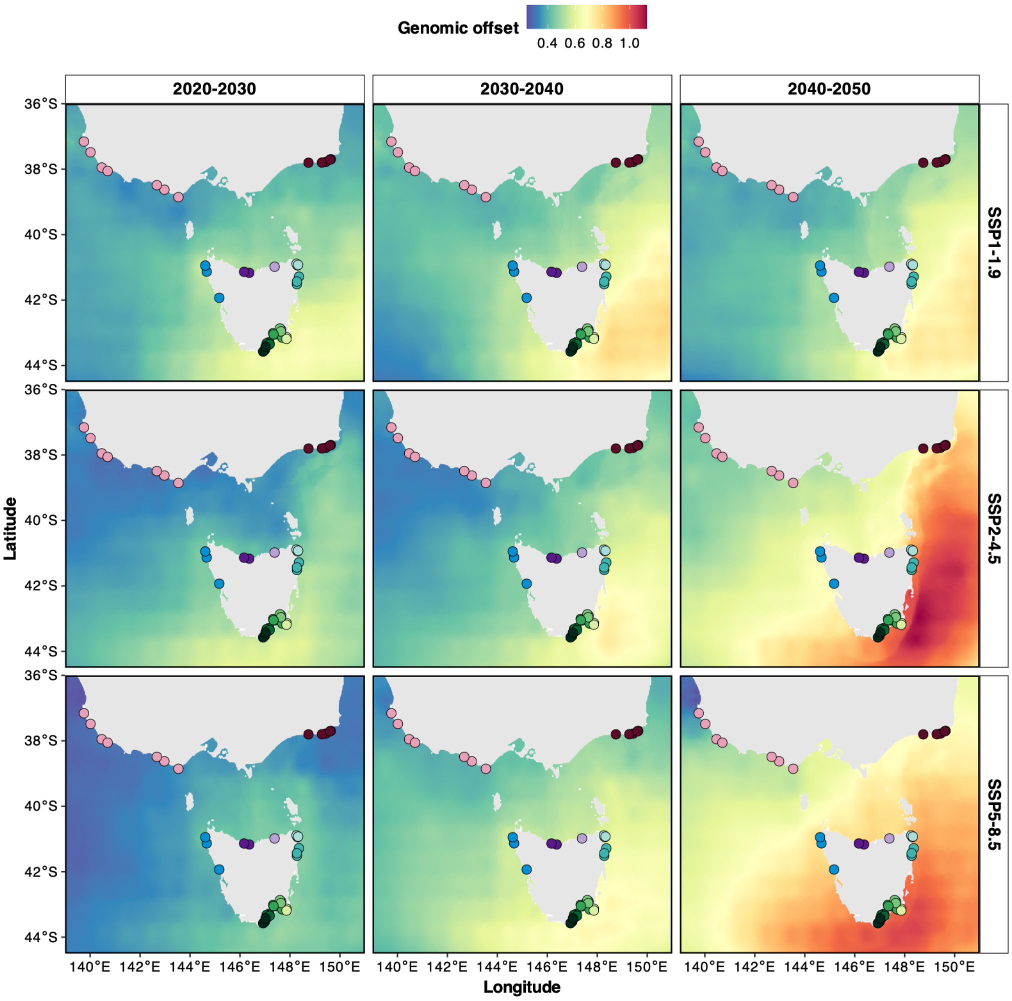



**Figure S22. Predicted genomic offset of giant kelp across the southeastern Australian shelf.** Genomic offset is the eigenvalue-weighted Euclidean distance between present-day (2010–2020) and predicted future adaptive genetic composition. It was projected from an adaptively enriched redundancy analysis of the GEA candidate loci (first two constrained axes) fitted on the selected environmental predictors with future projections in *Bio-ORACLE* v3 (all except PAR). Rows show emissions scenarios (SSP1-1.9, SSP2-4.5 and SSP5-8.5) and columns show decades (2020–2030, 2030–2040 and 2040–2050). Higher values indicate a greater predicted mismatch between current genetic composition and future conditions. Points mark sampling sites, coloured by population as in Figure 1.
